# Mid-strand anchors reduce sequencing coverage in DNA data storage without sacrificing density

**DOI:** 10.64898/2026.12.14.773921

**Authors:** Puru Sharma, Gary Goh Yipeng, Bin Gao, Zhangyuan Lin, Deepak Sharma, Weng-Fai Wong

## Abstract

DNA-based data storage offers exceptional information density and long-term stability, but high synthesis and sequencing costs remain barriers to practical adoption. Insertions and deletions introduced during sequencing cause alignment errors during trace reconstruction, increasing the sequencing coverage required for reliable data recovery. Here, we allocate a portion of the redundancy traditionally reserved for outer error correction to a short, predefined sequence, termed an anchor, at the center of each DNA strand. The anchor enables independent reconstruction of the two halves of a strand, limiting the propagation of alignment errors. In our wet-lab experiments, an eight-nucleotide anchor reduces the mean minimum coverage required for byte-exact file recovery by 23.7–39.5% across multiple reconstruction methods, without increasing synthesis requirements or reducing storage density. Coverage reductions of 19.7–20.6% persist when read-level error distributions are matched between the experimental libraries. Simulations demonstrate coverage reductions of 21.1–32.3% across Reed–Solomon and low-density parity-check codes, with benefits extending to larger DNA pools of up to 10,200 strands. These findings demonstrate the benefits of allocating redundancy to address alignment errors during reconstruction, reducing sequencing requirements without sacrificing storage density.

## 1 Introduction

The growing demand for long-term digital data storage has motivated the exploration of synthetic DNA as an alternative to conventional storage media [1, 2]. DNA offers volumetric storage densities potentially several orders of magnitude higher than those of conventional media [1, 3] and can preserve information for centuries or even millennia under suitable conditions [4]. Advances in synthesis and sequencing technologies have further improved the feasibility of DNA data storage [5, 6]. Recent systems have demonstrated random access through polymerase chain reaction (PCR) [3, 7–9], rewritable and portable storage architectures [10, 11], high-density encoding [12], automated storage workflows [13, 14], and molecular-level computation [15].

Despite these advances, high synthesis and sequencing costs, together with errors introduced throughout the storage pipeline, remain barriers to practical adoption [3, 16, 17]. During data retrieval, sequencing produces multiple noisy copies of the originally encoded DNA strands. These reads are grouped according to their likely strand of origin through clustering [18], and the original sequence is estimated from each cluster through a process known as *trace reconstruction* [19–24]. Outer error-correcting codes (ECCs), such as Reed–Solomon (RS) and low-density parity-check (LDPC) codes, subsequently correct residual reconstruction errors and recover missing information [3, 4, 25].

A major challenge in trace reconstruction, particularly for nanopore sequencing, is the presence of insertions and deletions (indels) alongside substitution errors [5, 6]. Unlike substitutions, indels disrupt the correspondence between nucleotide positions in a read and those in the original sequence. An unresolved insertion or deletion can therefore shift many subsequent nucleotides, converting a local error into multiple erroneous symbols for the outer ECC decoder [16, 21, 22]. Increasing sequencing coverage, defined as the average number of reads per reference strand, generally improves reconstruction accuracy but requires more sequencing to retrieve the stored information.

Alternative approaches employ inner error-correcting codes, such as HEDGES and its variants, to enable recovery from individual noisy reads [26, 27]. However, the redundancy required for single-read decoding can substantially reduce storage density. For instance, a half-rate inner code dedicates half of its coded sequence capacity to redundancy, increasing the amount of DNA that must be synthesized. This is particularly important given the relatively high cost of DNA synthesis compared with sequencing [3, 17]. Moreover, multiple copies of encoded strands arise naturally through PCR amplification and repeated sampling during sequencing. Rather than designing each read to be independently decodable, we seek to exploit this existing multiplicity by allocating redundancy to facilitate trace reconstruction itself.

In this work, we introduce an architecture that reallocates redundancy from outer error correction to synchronization during trace reconstruction to improve end-to-end data recovery. Building on the use of synchronization markers in DNA storage [22], we embed a short, predefined nucleotide sequence, termed a *mid-strand anchor*, at the centre of each encoded strand. Locating the anchor within noisy reads allows the two halves of a strand to be reconstructed independently, limiting the propagation of alignment errors without requiring modifications to the underlying reconstruction algorithms. Rather than adding redundancy, we reserve a portion of the existing outer ECC redundancy for the anchor, preserving both the synthesis budget and storage density. The resulting improvement in reconstruction accuracy outweighs the reduction in outer error-correcting capacity in our experiments, enabling reliable data recovery at lower sequencing coverage.

We evaluate the proposed architecture by comparing two DNA storage systems, with and without mid-strand anchors, under identical synthesis budgets and storage densities. We consider both RS and long-block LDPC outer codes [28] and evaluate the effect of anchoring on five trace reconstruction algorithms [3, 16, 21, 23, 29]. Our evaluation comprises reconstruction benchmarks on previously published nanopore datasets [22, 24, 30], end-to-end simulations using a neural sequencing error model [16, 31], and wet-lab experiments involving DNA synthesis, PCR amplification, and Oxford Nanopore sequencing. In our wet-lab experiments with RS codes, the use of anchors reduces the mean minimum sequencing coverage required for byte-exact file recovery by 23.7–39.5%, with reductions of 19.7–20.6% persisting after matching read-level error distributions between the two libraries. In simulations, anchors reduce the required coverage by 26.0–32.3% with RS codes and 21.1–25.9% with LDPC codes. These benefits extend to larger DNA pools, with coverage reductions of up to 33.3% for a simulated archive of 10,200 strands encoding 336 kB of data. Mid-strand anchors therefore reduce sequencing coverage while preserving storage density.

## 2 Results

### 2.1 Anchor-based DNA storage architecture

Our architecture introduces a short, predefined nucleotide sequence at the centre of each encoded DNA strand, while retaining the conventional strand index, primers and outer ECC [3, 16, 21]. The same anchor is embedded in every strand belonging to a file, including parity strands (Fig. 1a). During retrieval, reads are clustered according to their likely strand of origin. The anchor is then located within individual reads, and the corresponding left and right segments within each cluster are reconstructed independently. The two consensus sequences are concatenated before outer ECC decoding. This approximately halves the length of each reconstruction problem without requiring additional primers or indices.

**Fig. 1.**
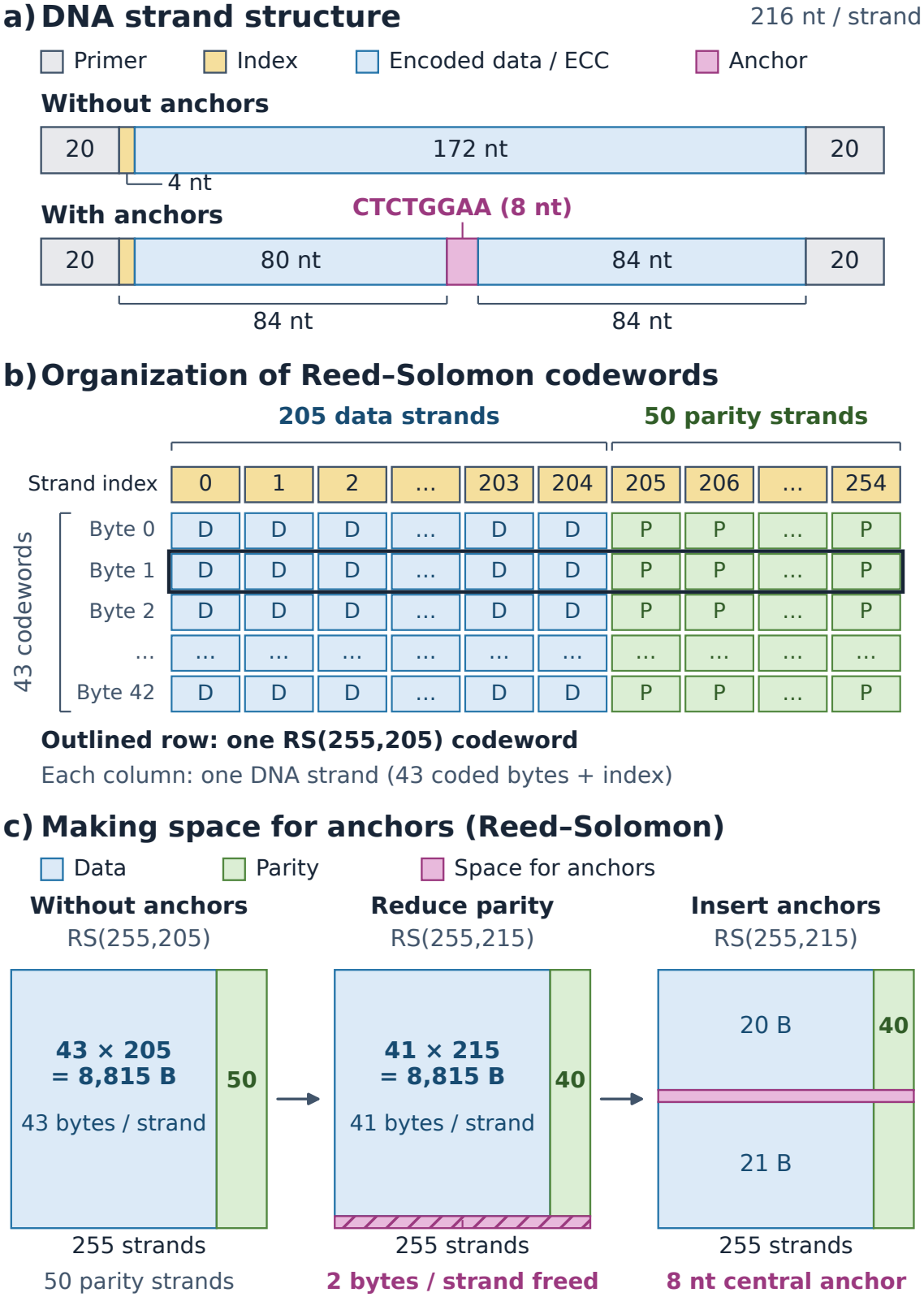
Anchor-based DNA storage architecture. **(a)** Structure of DNA strands with and without mid-strand anchors. Both configurations use 216-nucleotide strands, including two 20-nucleotide primers and a four-nucleotide strand index. The eight-nucleotide anchor CTCTGGAA partitions the sequence between the primers into two 84-nucleotide segments for independent reconstruction. **(b)** Organization of Reed–Solomon codewords in the configuration without anchors. Each column corresponds to a DNA strand, and each row forms an independent RS(255,205) codeword comprising 205 data bytes and 50 parity bytes. The outlined row highlights an individual codeword. The 43 codewords are encoded and decoded independently across the corresponding byte positions of the 255 strands. **(c)** Reallocation of redundancy to accommodate anchors in a Reed–Solomon-based storage system. Increasing the outer code rate from 205/255 to 215/255 allows the same 8,815 bytes of data to be encoded using 41 instead of 43 bytes per strand. The resulting two bytes of available capacity per strand are used to embed an eight-nucleotide anchor at the centre of each strand, without changing the number or length of the synthesized strands.

To compare the two architectures at a fixed synthesis budget, we encode the same 8,815-byte file in 255 strands of 216 nucleotides. Each strand contains two 20-nucleotide primers, a four-nucleotide index and 172 nucleotides available for data, error-correction information and, where applicable, the anchor. Without anchors, these 172 nucleotides encode 43 bytes per strand, and an RS(255,205) code provides 50 parity strands.

Figure 1b illustrates the organization of the Reed–Solomon codewords. The encoded data are arranged in a matrix in which each column corresponds to a DNA strand and each row forms an independent codeword. In the configuration without anchors, the matrix comprises 43 codewords, each containing 205 data bytes and 50 parity bytes. During retrieval, reconstructed strands are assigned to columns according to their decoded indices, and error correction is performed independently across each row. An unresolved insertion or deletion during trace reconstruction can therefore displace multiple subsequent bytes within a strand, introducing symbol errors into several codewords. By limiting the propagation of alignment errors, anchors reduce the burden on the outer ECC. Even partially correct strand reconstructions can contribute correctly positioned symbols to individual codewords.

Figure 1c illustrates how space for anchors is created. Increasing the RS code rate from 205/255 to 215/255 reduces the number of parity strands from 50 to 40. Distributing the file across 215 instead of 205 data strands reduces the encoded capacity required per strand from 43 to 41 bytes, since 205 × 43 = 215 × 41 = 8,815 bytes. The eight nucleotides thereby made available in every strand are used for the anchor. Both configurations encode the file without padding and have the same total designed strand length of 55,080 nucleotides, including primers. We make an equivalent reallocation for LDPC by reducing the number of parity bits.

### 2.2 Effect of mid-strand anchors on alignment errors

The propagation of alignment errors depends on how reads are aligned during trace reconstruction. In single-sided Bitwise Majority Alignment (BMA) [3], an alignment error introduced early in reconstruction can affect subsequent positions. Double-Sided BMA (DBMA) [21] reconstructs from both ends, improving accuracy near the ends but concentrating alignment errors towards the centre. A mid-strand anchor introduces an additional alignment reference point that limits this propagation.

Alongside BMA and DBMA, we evaluate Partial Order Alignment (POA) [16, 29], Bidirectional Beam Search (BBS) [23], and an ensemble of DBMA and POA (hereafter termed Ensemble). Ensemble independently generates both consensus candidates and selects the one minimizing the sum of edit distances to the reads in the cluster, breaking ties in favour of DBMA. We first examine the spatial distribution of reconstruction errors using DBMA, POA and BBS at 10× coverage.

On the previously published Microsoft nanopore dataset [22], using the central eight nucleotides of each 110-nucleotide reference sequence as a known anchor replaces the 12.3% central error peak of DBMA with two smaller peaks of 5.1% and 6.6% (Fig. 2a). POA and BBS also exhibit lower error rates across much of the strand.

**Fig. 2.**
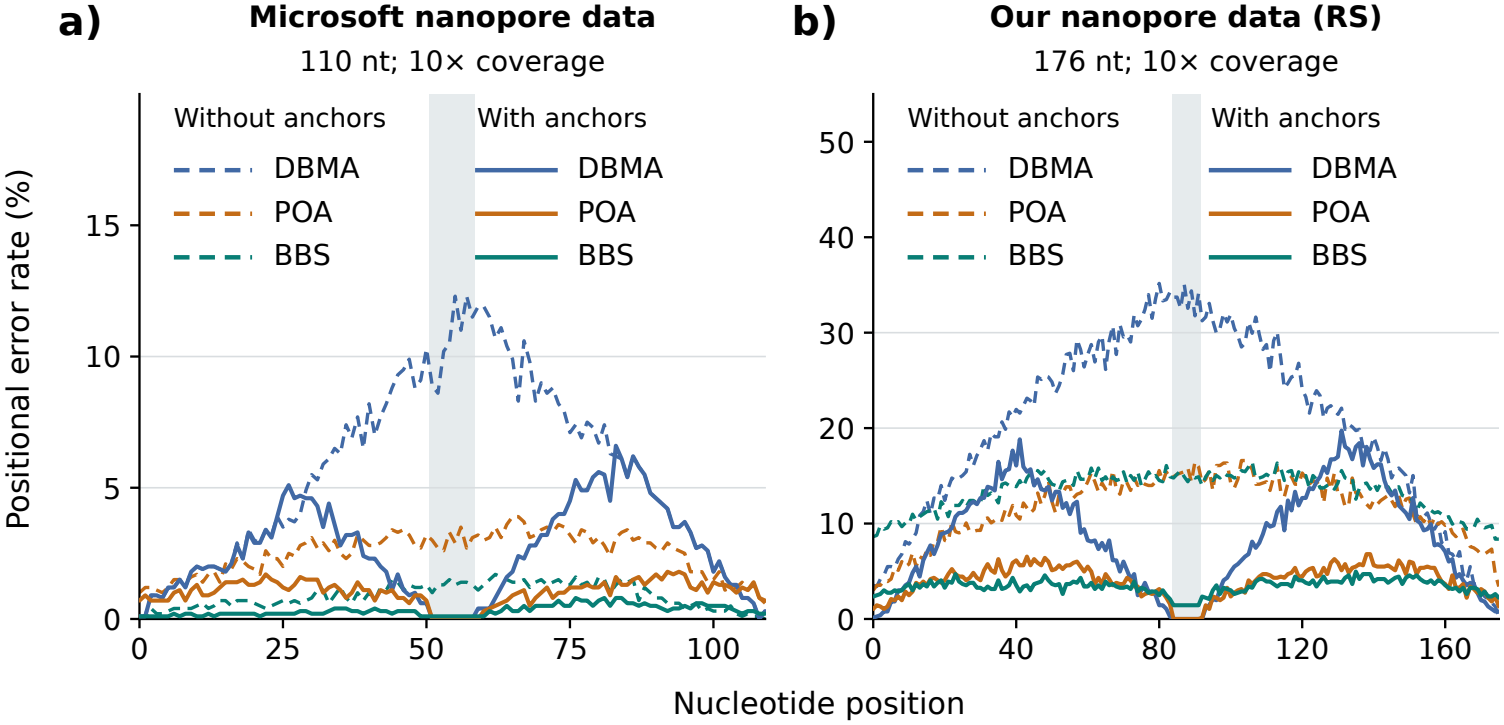
Effect of mid-strand anchors on positional reconstruction errors. **(a)** Positional base error rates on 1,000 clusters from the previously published Microsoft nanopore dataset comprising 110-nucleotide reference strands [22]. The central eight nucleotides of each reference strand are used as a known anchor. **(b)** Positional base error rates on our experimentally sequenced Reed–Solomon libraries comprising 176-nucleotide sequences excluding primers, with and without the physically embedded anchor CTCTGGAA. Results are averaged over 255 strands and three independent read draws per configuration, with a mean raw read edit rate of approximately 9.55%. Both panels compare DBMA, POA and BBS at 10× coverage. Dashed and solid lines represent reconstruction without and with anchors, respectively. Shaded regions indicate the anchor positions.

The effect is more pronounced in our experimentally sequenced libraries of 176-nucleotide sequences, where we compare physically embedded anchors against unanchored strands at higher read error rates (Fig. 2b). The maximum positional error rate decreases from 35.2% to 19.7% for DBMA, from 16.6% to 6.8% for POA, and from 16.5% to 5.0% for BBS. Whereas DBMA exhibits two distinct error peaks corresponding to the independently reconstructed segments, POA and BBS show reductions across much of the strand. Thus, the effect of anchoring is not restricted to reconstruction methods that explicitly align reads from both ends. These reductions are particularly relevant to outer ECC decoding, for which the positions of reconstructed symbols must be preserved.

### 2.3 Design and localization of mid-strand anchors

Reliable anchor localization enables accurate partitioning of noisy reads. We examine how the anchor sequence, its length and the search-window width influence localization and reconstruction accuracy.

To prevent exact self-overlapping matches, we choose an anchor sequence *A* with no proper prefix identical to a suffix:

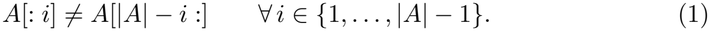

This condition eliminates ambiguity arising from exact self-overlapping matches. Restricting the search window further limits spurious matches to surrounding payload sequences. For anchors of even length, suitable motifs can be constructed using disjoint sets of nucleotides in their two halves. The sequence CTCTGGAA, used in our physical experiments, satisfies this condition, has 50% GC content and contains no homopolymer longer than two nucleotides.

Short anchors consume less redundancy but are more likely to match unrelated sequences. To examine this trade-off, we evaluate anchor motifs of lengths two to twelve nucleotides using the Seq2seqRNN-176 simulator [16, 31] at 6× and 10× coverage (Fig. 3a). Most of the improvement in positional accuracy is achieved with four- to eight-nucleotide anchors, with no consistent improvement at greater lengths. At 6× coverage, an eight-nucleotide anchor increases positional accuracy from 83.78% to 92.35% for DBMA and from 89.76% to 95.35% for POA. Both exceed the respective accuracies obtained without anchors at 10× coverage (89.88% and 94.40%). Increasing the anchor length from four to eight nucleotides raises the unique-best-match rate from 74.67% to 88.42% at 6× coverage. We select an eight-nucleotide anchor based on its reconstruction accuracy, unique-best-match rate and byte-aligned length, corresponding to two bytes of encoded capacity per strand.

**Fig. 3.**
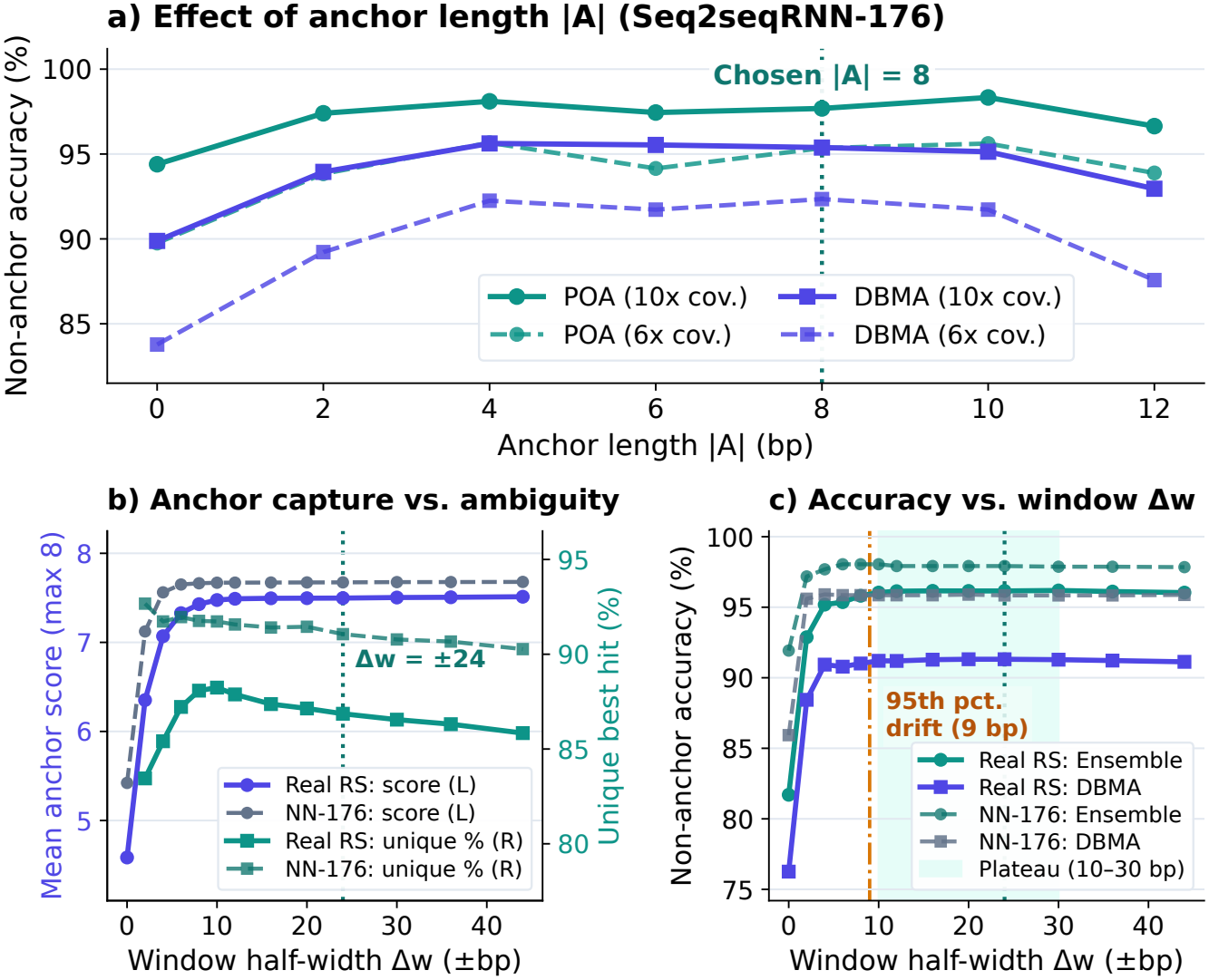
Effect of anchor length and search-window width on anchor-guided reconstruction. **a**, Positional reconstruction accuracy, excluding anchor positions, for DBMA and POA at 6× and 10× coverage on 176-nucleotide strands simulated using Seq2seqRNN-176. The vertical dotted line indicates the selected anchor length of eight nucleotides. **b**, Effect of search-window half-width Δ*w* on anchor matching in experimentally sequenced Reed–Solomon libraries (Real RS) and simulated reads (NN-176). The mean best anchor similarity score, defined as eight minus the minimum edit distance, is shown on the left axis, and the percentage of reads with a unique best match is shown on the right axis. **c**, Positional reconstruction accuracy of DBMA and Ensemble reconstruction as a function of search-window half-width on the same datasets. The orange dashed line indicates the 95th percentile of absolute anchor displacement in experimental reads, and the shaded region indicates the range of window widths over which reconstruction accuracy remains stable. The selected search-window half-width is 24 nucleotides.

Insertions and deletions preceding the anchor displace it from its expected position. In our experimental reads, this displacement has a mean of −1.66 nucleotides and a standard deviation of 5.29 nucleotides, with 95% of absolute displacements not exceeding nine nucleotides. We search for the anchor within a window of half-width Δ*w* around its expected position. A narrow window may exclude the true anchor, whereas a wider window admits more potential spurious matches.

On experimental reads, increasing Δ*w* from zero to ten nucleotides improves the mean best anchor similarity score from 4.58 to 7.48 out of eight (Fig. 3b). Further widening the window yields little improvement in similarity, while the unique-best-match rate declines from 88.24% at Δ*w* = 10 to 85.84% at Δ*w* = 44. Because the unique-best-match rate also depends on the search-window width, we evaluate downstream reconstruction accuracy to assess the effectiveness of anchor localization (Fig. 3c). Increasing the half-width from zero to ten nucleotides raises positional accuracy from 76.26% to 91.20% for DBMA and from 81.70% to 96.04% for Ensemble. Across the tested half-widths between 10 and 30 nucleotides, accuracy varies by less than 0.2 percentage points for both methods, with similar stability on simulated reads. We therefore use an eight-nucleotide anchor and a half-width of 24 nucleotides, within the range over which reconstruction accuracy remains stable, for the end-to-end experiments.

### 2.4 Trace reconstruction accuracy and computational efficiency

We extend the comparison to all five reconstruction methods using three published nanopore datasets [22, 24, 30], our experimentally sequenced RS libraries and Seq2seqRNN-176 reads. The datasets span reference sequence lengths of 108–176 nucleotides and mean read edit rates of 3.7–9.8%. For the published datasets, we use the central eight nucleotides of each reference as a known anchor rather than a physically embedded motif. All comparisons are performed at ten reads per cluster, with positional accuracy evaluated outside the anchor region.

Anchoring improves positional accuracy in 24 of 25 algorithm–dataset comparisons, with one tie at the reported precision (Table 1). Improvements are particularly pronounced on noisier datasets. On our physical DNA libraries, positional error rates decrease by 51.0–67.9% across the five algorithms, including POA and BBS. Exact strand recovery improves in 21 of 25 comparisons; for example, on our experimental reads, BBS improves from 58.0% to 67.1%. Improvements in positional accuracy directly benefit outer ECC decoding because partially reconstructed strands can contribute correctly positioned symbols to individual codewords.

**Table 1.** Trace reconstruction accuracy and runtime with and without mid-strand anchors. Comparison of five reconstruction algorithms across five datasets at a fixed coverage of ten reads per cluster. We report positional reconstruction accuracy excluding anchor positions, exact strand recovery rate, and single-threaded reconstruction runtime per cluster. Reference sequence lengths and mean raw read edit rates are indicated beneath the dataset names in the first section. The columns *w/o* and *w/* denote reconstruction without and with an eight-nucleotide anchor, respectively. Bold values indicate the better result in each comparison, with both values highlighted in the case of a tie.

|  | **BMA** |  | **DBMA** |  | **POA** |  | **Ensemble** |  | **BBS** |  |
| **Dataset** | *w/o* | *w/* | *w/o* | *w/* | *w/o* | *w/* | *w/o* | *w/* | *w/o* | *w/* |
|---|---|---|---|---|---|---|---|---|---|---|
| **Positional reconstruction accuracy (%)** |  |  |  |  |  |  |  |  |  |  |
| Microsoft [22]<br>(110 nt, 5.9%) | 89.46 | **94.65** | 94.19 | **96.99** | 97.08 | **98.71** | 97.75 | **98.82** | 99.27 | **99.58** |
| Chandak [30]<br>(108 nt, 9.8%) | 73.98 | **86.10** | 84.45 | **91.58** | 89.94 | **95.54** | 91.86 | **96.56** | 94.26 | **98.24** |
| DNAformer [24]<br>(140 nt, 3.7%) | 98.37 | **99.05** | 99.21 | **99.55** | 99.51 | **99.84** | 99.74 | **99.90** | **99.99** | **99.99** |
| Our wet-lab RS<br>(176 nt, 9.7%) | 64.14 | **82.42** | 77.81 | **91.31** | 88.58 | **95.81** | 89.09 | **96.15** | 87.99 | **96.15** |
| Seq2seqRNN-176<br>(176 nt, 5.8%) | 84.79 | **91.26** | 92.28 | **95.84** | 95.50 | **97.82** | 95.88 | **97.92** | 96.44 | **99.07** |
| **Exact strand recovery (%)** |  |  |  |  |  |  |  |  |  |  |
| Microsoft | 64.4 | **68.8** | 64.2 | **66.8** | 85.8 | **88.0** | 88.2 | **90.0** | 95.6 | **96.6** |
| Chandak | 27.4 | **32.0** | 29.6 | **33.0** | 59.2 | **63.0** | 64.6 | **69.0** | 74.0 | **81.4** |
| DNAformer | **92.2** | 91.8 | 91.8 | **92.4** | 95.4 | **96.2** | 97.2 | **97.8** | 99.0 | **99.2** |
| Our wet-lab RS | 9.0 | **17.6** | 10.6 | **20.4** | 42.0 | **48.6** | 43.1 | **51.0** | 58.0 | **67.1** |
| Seq2seqRNN-176 | **53.7** | 52.5 | **54.5** | 53.3 | **82.0** | 81.2 | 82.4 | **84.7** | 88.6 | **91.8** |
| **Single-threaded runtime (ms/cluster)** |  |  |  |  |  |  |  |  |  |  |
| Microsoft | **0.35** | 0.43 | **0.69** | 0.73 | **0.47** | 0.49 | 1.21 | **1.11** | 2.45 | **1.95** |
| Chandak | **0.56** | 0.67 | **1.08** | 1.10 | **0.51** | 0.59 | 1.65 | **1.52** | 2.55 | **2.31** |
| DNAformer | **0.33** | 0.37 | **0.65** | 0.67 | 0.63 | **0.54** | 1.30 | **1.16** | 2.75 | **2.00** |
| Our wet-lab RS | **0.94** | 1.04 | 1.90 | **1.82** | 1.01 | **0.95** | 2.93 | **2.57** | 4.40 | **4.00** |
| Seq2seqRNN-176 | **0.64** | 0.71 | **1.25** | **1.25** | 0.96 | **0.87** | 2.27 | **1.98** | 4.21 | **3.75** |

Partitioning strands into shorter reconstruction problems reduces computational cost for several of the evaluated algorithms, including the cost of anchor localization. In single-threaded benchmarks, anchors reduce reconstruction runtime across all five datasets for Ensemble and BBS by approximately 8–13% and 9–27%, respectively. For BMA, however, anchor localization introduces a small computational overhead (Table 1).

We selected BBS for the end-to-end retrieval experiments based on its highest reconstruction accuracy across the evaluated datasets [23]. We also evaluate Ensemble to examine the benefits of anchoring with a computationally less expensive reconstruction method.

### 2.5 End-to-end data recovery using nanopore sequencing

To determine whether improved reconstruction compensates for reduced outer parity, we synthesized the two RS libraries described in Fig. 1, amplified them separately by PCR and sequenced them together on an Oxford Nanopore MinION R10.4.1 flow cell (see Methods). Primer demultiplexing yielded approximately 1.38 million reads without anchors and 3.08 million reads with anchors, with mean read edit rates of 9.67% and 9.44%, respectively (Supplementary Table S2).

For BBS and Ensemble, we perform ten paired randomized read-sampling trials from the two libraries. In each trial, we evaluate nested read sets in increments of 255 reads, corresponding to one unit of mean coverage, from 1× to 80× as needed. Each coverage evaluation includes blind clustering, trace reconstruction, strand index assignment and outer ECC decoding. We record the first tested coverage at which the recovered file matches the SHA-256 hash of the original file.

Despite having less outer ECC redundancy, the anchored configuration requires fewer reads in all ten paired trials for each reconstruction method (Fig. 4a). Mean minimum coverage decreases from 17.3× to 13.2× for BBS and from 28.1× to 17.0× for Ensemble, corresponding to reductions of 23.7% and 39.5%, respectively. Coverage requirements also vary less across trials with anchors (Table 2).

**Fig. 4.**
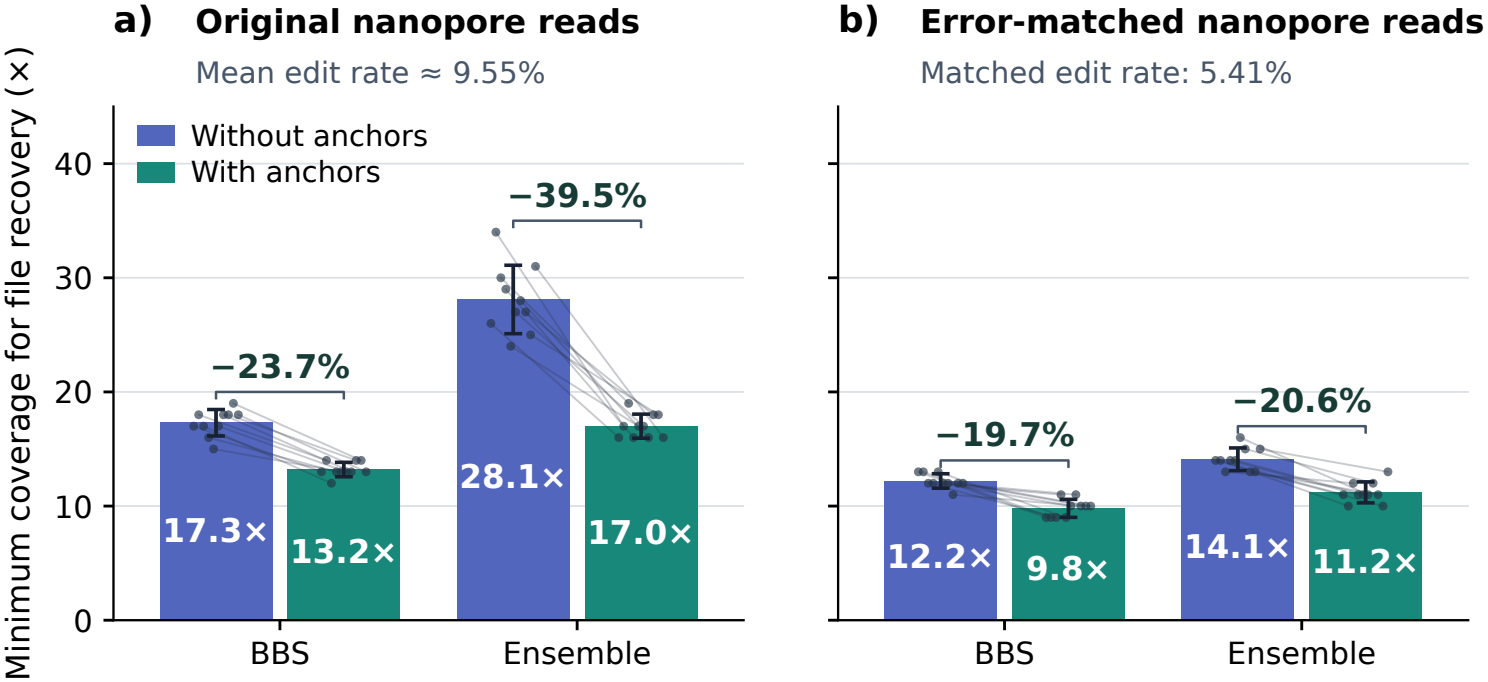
End-to-end data recovery with and without mid-strand anchors using nanopore sequencing. Both Reed–Solomon-based storage configurations encode the same 8,815-byte file using 255 DNA strands of identical length. **(a)** Minimum sequencing coverage required for byte-exact file recovery using reads from the original experimentally sequenced libraries. **(b)** Corresponding results using reads sampled from the same libraries to match the distributions of substitution, insertion and deletion errors at a mean edit rate of 5.41%. Bars represent the mean minimum coverage across ten paired read-sampling trials, and error bars indicate one standard deviation. Individual observations are shown as points, with lines connecting corresponding trials for the two configurations. Percentages above the bars indicate the relative reduction in mean minimum coverage achieved by introducing anchors.

**Table 2.** Minimum sequencing coverage for byte-exact file recovery. Each comparison encodes the same 8,815-byte file in 255 strands of identical length, with and without an eight-nucleotide anchor. Coverage is the number of sampled reads divided by 255. Values are means ± sample standard deviations across ten paired trials; all trials achieved exact file recovery in both configurations. Savings are calculated as coverage without anchors minus coverage with anchors. Relative reductions are expressed as percentages of the mean coverage without anchors. The 95% confidence intervals (CIs) are exact percentile bootstrap intervals for the mean paired savings (see Supplementary Section S5.3). W/T/L denotes the number of paired trials in which anchoring reduces, leaves unchanged, or increases the required coverage, respectively.

|  | **Coverage (×)** |  | **Savings (×)** |  |  |  |
| **Method** | **Without** | **With** | **Mean** | **95% CI** | **Reduction** | **W/T/L** |
|---|---|---|---|---|---|---|
| *Experimental nanopore reads (RS; 9.55% mean edit rate)* |  |  |  |  |  |  |
| BBS | 17.30 ± 1.16 | 13.20 ± 0.63 | 4.10 | [3.5, 4.6] | **23.7%** | 10/0/0 |
| Ensemble | 28.10 ± 3.00 | 17.00 ± 1.05 | 11.10 | [9.3, 13.1] | **39.5%** | 10/0/0 |
| *Error-matched experimental reads (RS; 5.41%)* |  |  |  |  |  |  |
| BBS | 12.20 ± 0.63 | 9.80 ± 0.79 | 2.40 | [1.7, 3.2] | **19.7%** | 10/0/0 |
| Ensemble | 14.10 ± 0.99 | 11.20 ± 0.92 | 2.90 | [2.3, 3.6] | **20.6%** | 10/0/0 |
| *Simulated nanopore reads (RS; 5.73%)* |  |  |  |  |  |  |
| BBS | 10.40 ± 1.07 | 7.70 ± 0.67 | 2.70 | [1.9, 3.5] | **26.0%** | 10/0/0 |
| Ensemble | 13.30 ± 1.42 | 9.00 ± 0.82 | 4.30 | [3.4, 5.3] | **32.3%** | 10/0/0 |
| *Simulated nanopore reads (LDPC; 5.73%)* |  |  |  |  |  |  |
| BBS | 11.40 ± 0.70 | 9.00 ± 0.94 | 2.40 | [1.5, 3.1] | **21.1%** | 9/0/1 |
| Ensemble | 16.20 ± 2.74 | 12.00 ± 1.56 | 4.20 | [2.6, 6.2] | **25.9%** | 10/0/0 |

To assess whether differences in read error rates between the two libraries explain the observed improvements, we repeat the evaluation using subsets of experimental reads sampled to match the joint distributions of substitution, insertion and deletion counts at each tested coverage. This produces a common mean edit rate of 5.41% (see Methods and Supplementary Section S3). Under these matched conditions, anchors still reduce the required coverage in every paired trial, with mean reductions of 19.7% for BBS and 20.6% for Ensemble (Fig. 4b). The paired 95% bootstrap confidence intervals exclude zero in all four comparisons (Table 2). The coverage savings therefore persist after controlling for these differences in read-level error composition.

### 2.6 End-to-end evaluation across error-correcting codes

We extend the end-to-end evaluation to LDPC codes to assess the benefits of anchoring across different outer ECC architectures. For a controlled comparison, we use the Seq2seqRNN sequencing error model [16, 31], retrained for 176-nucleotide sequences (Seq2seqRNN-176). Validation on held-out data shows agreement in read error composition, length distributions and downstream reconstruction accuracy (see Methods and Supplementary Section S1).

Whereas the RS configuration encodes corresponding byte positions across different strands, our LDPC configuration uses a long-block systematic irregular repeat–accumulate code [28, 32] spanning the entire 255-strand encoding unit. Codeword bits are interleaved across strands to distribute the effects of reconstruction errors and strand loss. For both outer codes, we use rates of 205/255 without anchors and 215/255 with anchors, while holding the synthesis budget and storage density constant.

Following the same retrieval procedure, we perform ten paired trials for each combination of outer code and reconstruction method (Fig. 5). Anchors reduce mean minimum coverage by 26.0% and 32.3% for RS with BBS and Ensemble, respectively, and by 21.1% and 25.9% for LDPC. All four paired confidence intervals exclude zero, and coverage decreases in 39 of 40 comparisons, with one loss for LDPC with BBS (Table 2).

**Fig. 5.**
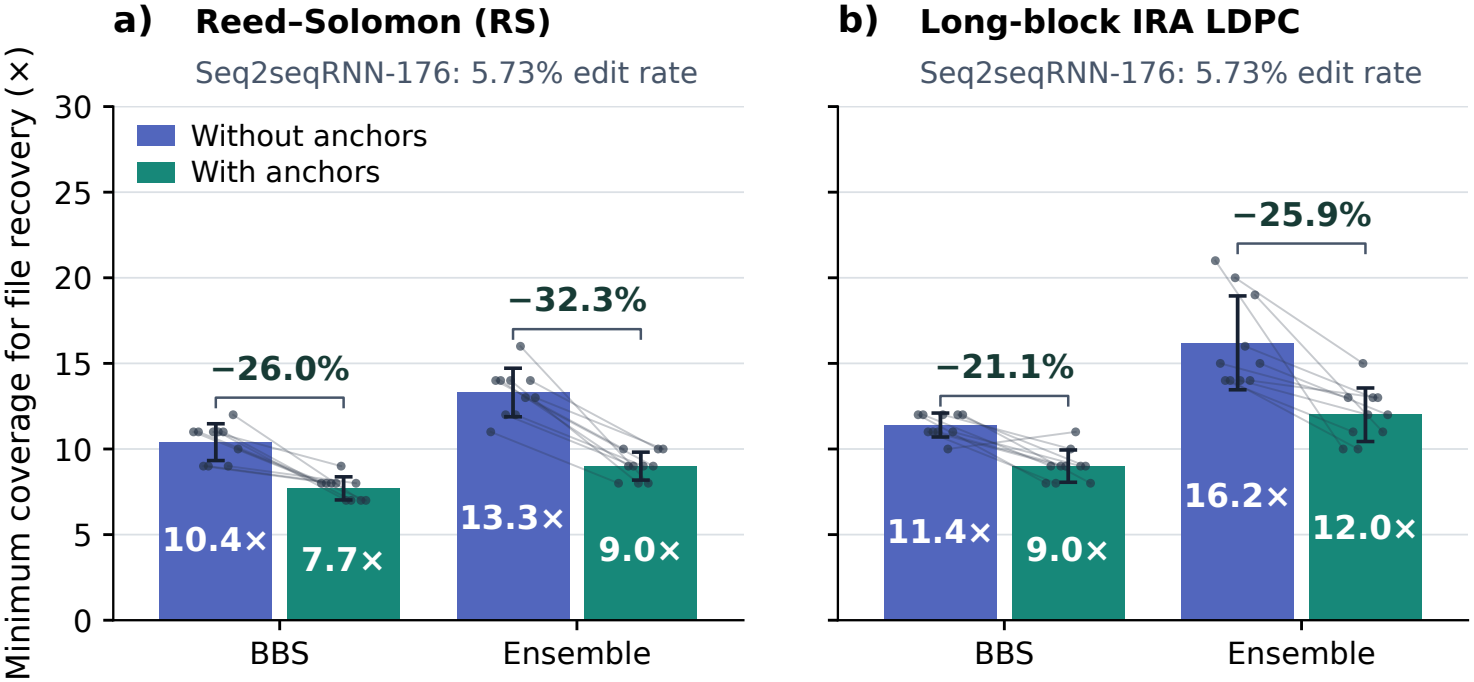
End-to-end data recovery with different outer error-correcting codes. Minimum sequencing coverage required for byte-exact file recovery using reads generated by the Seq2seqRNN-176 simulator, with a mean read edit rate of approximately 5.73%. **(a)** Reed–Solomon outer code. **(b)** Long-block systematic irregular repeat–accumulate LDPC outer code. Both evaluations compare storage configurations with and without anchors at identical synthesis budgets and storage densities. Bars represent the mean minimum coverage across ten paired trials, and error bars indicate one standard deviation. Individual observations are shown as points, with lines connecting corresponding trials. Percentages above the bars indicate the relative reduction in mean minimum coverage achieved by introducing anchors.

To further assess LDPC under experimentally observed errors, we use coset replay to evaluate the decoder with residual bit errors and strand erasures obtained from separately sequenced DNA storage libraries (Supplementary Section S4). At a matched read edit rate of 5.41%, anchors reduce mean required coverage by 14.4% for BBS and 10.6% for Ensemble, with the confidence interval excluding zero for BBS. At approximately 1.27% mean read edit rate, both anchored and unanchored configurations achieve file recovery at mean coverages of 4.7–5.0×, with confidence intervals for coverage savings including zero. These results illustrate how the effectiveness of redundancy allocation varies with the relative contributions of reconstruction errors and strand loss.

### 2.7 Scalability to larger DNA storage pools

Retrieval from larger DNA pools requires clustering reads from multiple encoding blocks and recovering every block of the stored file. Using Seq2seqRNN-176, we evaluate pools of 255, 2,040, 5,100 and 10,200 distinct strands, corresponding to 1, 8, 20 and 40 RS encoding blocks. The largest pool stores a 336 kB NASA Artemis II photograph (*Home in the Distance*). An eight-nucleotide index identifies both the encoding block and the strand within it. We compare RS(255,200) without anchors against RS(255,210) with eight-nucleotide anchors, storing 8,400 bytes per block in both configurations at the same synthesis budget (see Methods). We perform five paired trials at each pool size using BBS and Ensemble, with no prior knowledge of read-to-strand assignments during retrieval.

Coverage savings persist across the evaluated pool sizes (Fig. 6a), with anchors reducing the required coverage in 39 of 40 paired comparisons and tying in the remaining comparison. At 10,200 strands, mean minimum coverage decreases from 10.0× to 8.4× for BBS and from 16.2× to 10.8× for Ensemble, reductions of 16.0% and 33.3%, respectively. For Ensemble, this corresponds to 55,080 fewer sampled reads to recover the complete 336 kB file.

**Fig. 6.**
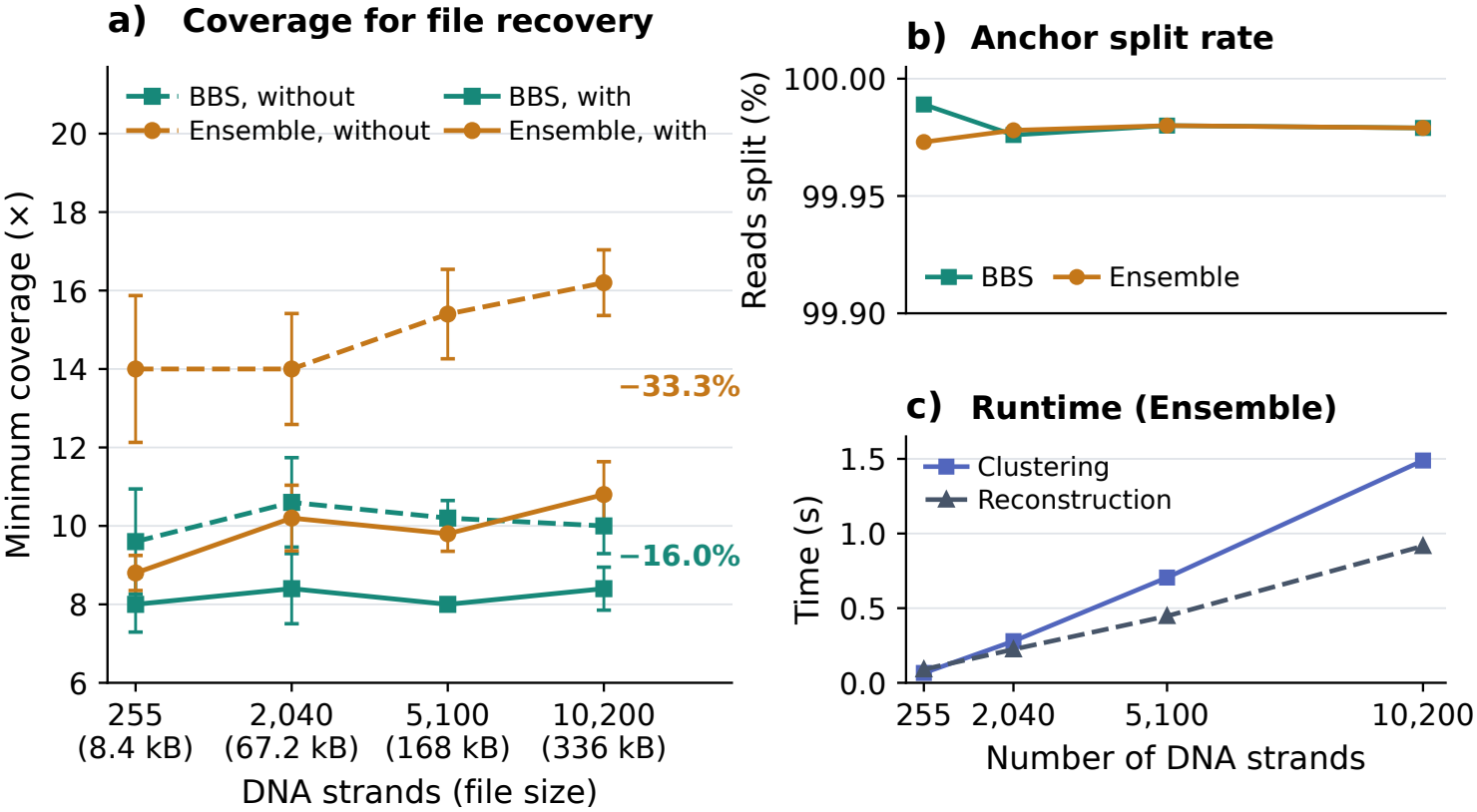
Scalability of anchor-based DNA data storage to larger strand pools. End-to-end retrieval experiments using Seq2seqRNN-176 on DNA pools comprising 255 to 10,200 strands, corresponding to stored file sizes of 8.4 to 336 kB. **a**, Minimum sequencing coverage required for byte-exact recovery of all encoding blocks using BBS and Ensemble reconstruction. Dashed and solid lines represent configurations without and with anchors, respectively. Points and error bars indicate the mean and sample standard deviation across five paired trials at each pool size. Percentages indicate the relative coverage reductions at the largest pool size. **b**, Mean percentage of reads successfully split using the anchor for both reconstruction methods. **c**, Mean wall-clock times for clustering and reconstruction in the configuration with anchors using Ensemble reconstruction and 32 threads.

Mean anchor split rates remain between 99.97% and 99.99% across the four pool sizes (Fig. 6b), consistent with localization operating on individual reads. At the largest pool size, clustering and anchor-guided Ensemble reconstruction take approximately 1.49 and 0.92 seconds, respectively, using 32 threads (Fig. 6c).

## 3 Discussion

Our results demonstrate that reallocating redundancy from outer error correction to synchronization during trace reconstruction improves DNA data retrieval efficiency. By reserving part of the outer ECC redundancy for internal synchronization, we limit the propagation of alignment errors during trace reconstruction. In our nanopore sequencing experiments, the improvement in reconstruction accuracy outweighs the reduction in outer error-correcting capacity, reducing the coverage required for exact file recovery by up to 39.5% at the same synthesis budget. The improvements observed across multiple reconstruction algorithms and both RS and LDPC codes demonstrate the applicability of anchoring across different reconstruction and error-correction architectures.

Inner error-correcting codes and synchronization markers have previously been used to address insertion and deletion errors in DNA storage. HEDGES and its variants introduce redundancy within individual strands to enable decoding from noisy reads [26, 27]. Coded trace reconstruction methods, such as Trellis-BMA, incorporate additional sequence structure into reconstruction [22], while recent work has investigated marker-guided decoding for image recovery [33]. Our approach uses a known sequence to partition the reads before reconstruction, allowing existing reconstruction algorithms to operate on shorter sequences without modification. The space required for the anchor is obtained by reducing outer ECC redundancy, preserving the overall storage density. Physically synthesizing shorter DNA strands could similarly limit the propagation of alignment errors, but would require additional primers and strand indices.

Reducing sequencing requirements without increasing the amount of DNA synthesized is particularly attractive given the relatively high cost of DNA synthesis [3, 17]. Anchoring also reduces reconstruction runtime for Ensemble and BBS across all five evaluated datasets. Lower sequencing coverage requirements provide opportunities to reduce sequencing time and repeated retrieval costs, particularly when sequencing can be terminated once sufficient reads have been collected. The resulting cost savings depend on library preparation costs and sequencing throughput.

The optimal allocation of redundancy depends on the relative contributions of reconstruction errors and strand erasures to retrieval failure. An RS code with *n* − *k* parity symbols can correct *e* unknown symbol errors and *s* known erasures per codeword when 2*e* + *s* ≤ *n* − *k*. In our anchored RS configuration, the correction budget decreases from 50 to 40 parity symbols. The coverage reductions observed in our sequencing experiments demonstrate that improved reconstruction outweighs this reduction in outer error-correcting capacity under the evaluated conditions. Greater outer parity becomes particularly valuable in erasure-dominated retrieval regimes. Our LDPC coset-replay experiments across two read error regimes illustrate this relationship (Supplementary Section S4).

Anchor length, sequence and placement provide additional design parameters that can be adapted to strand length, sequencing error profiles and reconstruction algorithms. In our experiments, a single eight-nucleotide anchor achieves comparable reconstruction accuracy to two four-nucleotide anchors while providing higher unique-best-match rates (Supplementary Section S5.1). Multiple synchronization points may be advantageous for longer strands. Anchors may also complement storage architectures that account for position-dependent reconstruction accuracy, such as Gini storage and DNAMapper [21], or learned reconstruction methods such as DNAformer [24]. Mid-strand anchors can be integrated into DNA storage architectures supporting block-level random access [34] without modifying their primer-based addressing schemes, further reducing the sequencing coverage required for block retrieval. The joint optimization of anchor parameters and outer ECC rates provides a further opportunity to reduce the coverage required for file recovery.

Our direct end-to-end physical experiments evaluate two 255-strand RS libraries sequenced together under identical sequencing and basecalling conditions. Repeated read subsampling characterizes retrieval variability within this sequencing run, while matched-error sampling controls for differences in substitution, insertion and deletion counts. Independent synthesis and sequencing experiments would additionally characterize variability across experimental runs. Differences in strand abundance and sequence-dependent errors remain possible sources of variation between the libraries. Seq2seqRNN-176 enables controlled end-to-end evaluation across outer ECC architectures and DNA pools of increasing size. The simulator reproduces empirical read error distributions, positional error profiles and downstream reconstruction accuracy on held-out spliced nanopore data (Supplementary Section S1). These spliced reads may differ from natively sequenced 176-nucleotide strands in their long-range error dependencies. Further evaluations with larger physical DNA pools and additional sequencing technologies would help characterize the operating regimes of anchor-based DNA storage. Measuring file recovery probabilities at fixed sequencing coverages would complement the minimum successful coverage metric considered in this study.

Our findings motivate the joint design of trace reconstruction and outer error correction in DNA storage systems. When alignment errors contribute substantially to retrieval failure, reserving part of the available redundancy for internal synchronization reduces sequencing requirements without sacrificing storage density.

## 4 Methods

### 4.1 Encoding architecture and outer error-correcting codes

All 255-strand end-to-end experiments encode the same 8,815-byte JPEG image (baba_smol.jpg; SHA-256: db94b3a51630529cbbd20d8a2e2bef652b6d2390463eaada1668aae47c72cb0e) into *n* = 255 DNA strands under an identical synthesis budget of 216 nucleotides per strand (55,080 synthesized nucleotides in total, including two 20-nucleotide PCR primers). Removing the flanking primers yields a 176-nucleotide sequence per strand. Binary data are mapped directly at two bits per nucleotide (A = 00, C = 01, G = 10, T = 11), and the first four nucleotides (eight bits) of every strand encode its zero-based strand index (0–254).

#### Reed–Solomon outer code

In the configuration without anchors, the 8,815-byte file is arranged as a matrix of 43 rows by 205 data bytes and encoded row-wise using a systematic RS(255, 205) code over GF(2^8^), producing 50 parity strands (Fig. 1b). Each strand carries 43 coded bytes (172 nucleotides) together with its four-nucleotide index, giving 176 nucleotides between the primers. In the configuration with anchors, the same 8,815 bytes are arranged as 41 rows by 215 data bytes and encoded row-wise using RS(255, 215), reducing outer parity from 50 to 40 strands and freeing two bytes (eight nucleotides) per strand without padding. The fixed eight-nucleotide anchor CTCTGGAA is inserted at zero-based offset 84—between nucleotides 83 and 84 of the 168-nucleotide indexed payload—restoring the exact 176-nucleotide length and partitioning each strand into two 84-nucleotide segments (Fig. 1a). During decoding (reedsolo), missing strands and reconstructed consensuses with invalid lengths are supplied explicitly as known erasure positions.

#### Long-block systematic IRA LDPC outer code

To evaluate LDPC codes at the same synthesis budget and code rates as the RS configurations, we construct a systematic irregular repeat–accumulate (IRA) LDPC code [28, 32] spanning the entire 255-strand encoding unit (Supplementary Section S2). Both configurations encode *K* = 70,520 information bits. Without anchors, the codeword contains *N* = 87,720 bits, including *M* = 17,200 parity bits, giving a code rate of *R* = 205/255. With anchors, the codeword contains *N* = 83,640 bits, including *M* = 13,120 parity bits, giving *R* = 215/255.

The parity-check matrix is 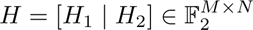, where *H*_1_ is a balanced sparse matrix with distinct columns of weight four and *H*_2_ is a lower bidiagonal accumulator matrix. The invertibility of *H*_2_ ensures that *H* has full row rank and enables linear-time systematic encoding through forward substitution. The columns of *H* are nonzero and distinct, precluding weight-one and weight-two codewords.

Codeword bits are interleaved in round-robin order across the 255 strands to distribute the effects of strand loss and localized reconstruction errors. Decoding is performed using serial product–sum belief propagation (ldpc v2.4.1, maximum 100 iterations). Bits from valid reconstructed strands are assigned a prior error probability of 0.02, while bits from missing or invalid-length strands receive an erasure prior of 0.50.

### 4.2 DNA synthesis, PCR amplification, and Oxford Nanopore sequencing

Two 255-strand Reed–Solomon libraries—without anchors (forward primer ATGCGCTGTATGTAACGACC, reverse primer GCGACATGATGGCCACTTAT) and with anchors (forward primer ATTACGACCGAACCTATGCG, reverse primer ACCGGCTAATTGACCTAACG)— were synthesized as commercial Gene Fragments by Twist Bioscience, and the corresponding PCR primers were obtained from Integrated DNA Technologies (IDT). Synthesized DNA pools were resuspended in IDTE buffer (pH 8.0, IDT) to 5 ng *µ*L*^−^*^1^.

Each library was amplified in a separate 50 *µ*L PCR reaction containing 25 *µ*L of 2× Phusion Plus PCR Master Mix (Thermo Fisher Scientific), 0.5 *µ*M each of the forward and reverse primers, 1 *µ*L of resuspended template DNA, and nuclease-free water. Amplification was confirmed by electrophoresis of a 10 *µ*L aliquot on a 3% agarose gel, and the remaining 40 *µ*L of each reaction was purified using the Monarch PCR & DNA Cleanup Kit (T1030, New England Biolabs).

Purified amplicons (2 *µ*L per library) were pooled, and 200 fmol of pooled DNA (assuming an average amplicon length of 225 bp) was brought to 49 *µ*L in nuclease-free water for library preparation with the Ligation Sequencing Kit V14 (SQK-LSK114, Oxford Nanopore Technologies) according to the manufacturer’s instructions. A 100 fmol aliquot of the prepared library (12 *µ*L in elution buffer) was combined with 37.5 *µ*L Sequencing Buffer and 25.5 *µ*L Library Beads and loaded onto a MinION R10.4.1 flow cell (FLO-MIN114, Oxford Nanopore Technologies) primed with 1,170 *µ*L Flow Cell Flush and 30 *µ*L Flow Cell Tether without bovine serum albumin.

Sequencing was carried out for 42 h on a MinION Mk1C instrument using MinKNOW v22.12.5. Basecalling was performed using Guppy v6.4.6 with the fast basecalling model (260 bps), providing a higher-error sequencing dataset for evaluating the effectiveness of anchors under challenging reconstruction conditions. A minimum quality score of Q8 was applied, yielding 14,031,873 quality-passing reads in FASTQ format. Primer demultiplexing, orientation normalization, and flanking-primer trimming yielded 1,382,747 extracted payload reads without anchors and 3,075,903 payload reads with anchors (Supplementary Table S2).

### 4.3 Blind clustering, anchor localization, and trace reconstruction

Every end-to-end retrieval experiment operates without access to ground-truth strand identities or reference alignments.

#### Blind read clustering

Sampled 176-nucleotide payload reads are grouped into clusters using the seeded C++ Levenshtein clustering implementation from the DNA Storage Toolkit [16, 18] under its nanopore profile (strand length 176, target cluster count 255, similarity thresholds *θ*_low_ = 9 and *θ*_high_ = 127, cluster diameter 44, hash–anchor length difference 4, and 500 iterations). At most 255 largest clusters are retained, and clusters exceeding 100 reads are subsampled evenly to 100 reads before reconstruction.

#### Anchor localization and segment splitting

In the anchored configuration, each read within a cluster is scanned around the nominal anchor start position *p*_0_ within a search window [*p*_0_ − Δ*w, p*_0_ + Δ*w*] (with *p*_0_ = 84 and Δ*w* = 24 nucleotides for 176-nucleotide strands). The locator first searches for an exact occurrence of the anchor motif (CTCTGGAA), breaking ties by minimum distance to *p*_0_ and then leftmost start coordinate. If no exact match is present, all substrings of length |*A*| − *e*_max_ to |*A*| + *e*_max_ starting within [*p*_0_ − Δ*w, p*_0_ + Δ*w*] are scored by Levenshtein distance against the anchor up to a maximum edit threshold *e*_max_ = 3. Among valid candidates, the match minimizing the tuple (edit distance, |center−(*p*_0_ + |*A*|/2)|, |length − |*A*||, start) is selected. Reads with a valid match are partitioned into left and right fragments excluding the matched anchor region; the two sets of fragments are reconstructed independently to their target segment lengths (84 nucleotides each) and concatenated to form the 168-nucleotide coded sequence. If no read in a cluster yields a valid anchor match, the cluster falls back to baseline length or is marked as an erasure.

#### Trace reconstruction algorithms

We evaluate five consensus algorithms, applied identically to full strands without anchors and independently to left and right segments with anchors:

1. **BMA:** Single-sided Bitwise Majority Alignment [3], advancing read pointers left-to-right by majority vote.
2. **DBMA:** Double-Sided BMA [21], running forward and reverse passes and concatenating the first half of the forward consensus with the second half of the reverse consensus.
3. **POA:** Global Partial Order Alignment using spoa (v0.3.2, global alignment mode) [16, 29], followed by gap-column pruning and column-wise majority voting to match the target length.
4. **Ensemble:** Independent generation of DBMA and POA consensus candidates, selecting the candidate with the smaller sum of Levenshtein distances to the observed reads in the cluster (breaking ties in favour of DBMA).
5. **BBS:** Deterministic Rust implementation of Bidirectional Beam Search [23] (v0.2.0, beam width *b* = 20, *k*-mer range *k* ∈ [4, 63], *α* = 1.0). Clusters for which BBS emits an invalid length or non-ACGT sentinel are passed directly to the outer decoder as known erasures without fallback.

#### Strand index assignment

For 255-strand archives, reconstructed strands are assigned to the 255 known four-nucleotide index prefixes (0–254) by solving a minimum-cost rectangular assignment problem based on prefix edit distance, with unassigned indices passed to the outer decoder as erasures.

### 4.4 Positional error, anchor design, and cross-dataset benchmarks

To isolate trace reconstruction behaviour from clustering and outer decoding, we conducted controlled cluster-level benchmarks (Figs. 2–3 and Table 1).

#### Positional error analysis (Fig. 2)

On the published Microsoft nanopore dataset [22] (110-nucleotide references), we randomly sampled 1,000 clusters having at least 10 reads and subsampled each cluster to 10 reads. Because these strands do not carry a physically embedded motif, the central eight nucleotides of each reference strand (positions 51–58, zero-based) served as a known anchor, localized with Δ*w* = 18 nucleotides and *e*_max_ = 3. On our experimentally sequenced 176-nucleotide Reed–Solomon libraries, we grouped extracted reads by their nearest reference strand and averaged results across all 255 strands and three independent random draws of 10 reads per strand (765 clusters per configuration), comparing unanchored strands against physically anchored strands (CTCTGGAA at positions 84–91, Δ*w* = 24, *e*_max_ = 3). Positional error rate at coordinate *j* is defined as the fraction of clusters whose length-normalized consensus (truncated or right-padded to the reference length *L*) differs from the reference nucleotide at position *j*; invalid BBS erasure outputs are counted as errors at all positions. Non-anchor positional accuracy is computed as one minus the mean positional error rate across all non-anchor coordinates.

#### Anchor-length and search-window sweeps (Fig. 3)

To evaluate anchor length (|*A*| ∈ {0, 2, 4, 6, 8, 10, 12} nucleotides), we generated 200 random 176-nucleotide reference strands and embedded central prefix–suffix-disjoint motifs constructed from alternating {A,C} nucleotides in the first half and alternating {G,T} nucleotides in the second half (AG, ACGT, ACAGTG, ACACGTGT, ACACAGTGTG and ACACACGTGTGT). For each length, ten reads per strand were simulated with Seq2seqRNN-176 (using the first six reads for 6× coverage) and reconstructed using DBMA and POA with Δ*w* = 24 nucleotides and length-scaled edit cutoffs (*e*_max_ = 0 for |*A*| = 2, 1 for |*A*| = 4, 2 for |*A*| = 6, and 3 for |*A*| ≥ 8). To evaluate search-window half-width (Δ*w* ∈ {0, 2, 4, 6, 8, 10, 12, 16, 20, 24, 30, 36, 44} nucleotides), we sampled 10 reads per strand from our physically anchored RS library and from Seq2seqRNN-176 reads for the same 255 reference strands. Empirical anchor displacements were measured via a wide scan (Δ*w* = 44, *e*_max_ = 3). At each Δ*w*, we computed the minimum Levenshtein distance *d*_min_ across substrings of length |*A*|+{−1, 0, +1} starting within [84 − Δ*w,* 84 + Δ*w*], reporting the mean anchor similarity score (8 − *d*_min_), the fraction of reads with a single starting position achieving *d*_min_ (unique-best-match rate), and downstream non-anchor positional accuracy for DBMA and Ensemble.

#### Cross-dataset reconstruction and runtime benchmark (Table 1)

We evaluated all five reconstruction algorithms at 10 reads per cluster across five datasets: three published Oxford Nanopore benchmarks—Microsoft [22] (500 clusters, 110 nt, Δ*w* = 18), Chandak et al. [30] (500 clusters, 108 nt, Δ*w* = 18), and DNAformer [24] (500 clusters, 140 nt, Δ*w* = 20)—alongside our physical wet-lab RS libraries (255 clusters per arm, 176 nt, Δ*w* = 24) and Seq2seqRNN-176 simulated reads (255 clusters per arm, 176 nt, Δ*w* = 24). For the three published datasets, each strand’s central eight nucleotides served as a known anchor and were excluded from non-anchor positional accuracy calculations. Controlled single-threaded runtimes were measured sequentially on a single CPU thread (including bbs -t 1) on an idle Linux server with dual AMD EPYC 9355 processors (64 physical cores, 128 logical CPUs) to eliminate concurrency overhead.

### 4.5 Error-rate-matched sampling and LDPC coset-replay analysis

#### Error-rate-matched wet-lab sampling

Because the raw unanchored and anchored RS wet-lab libraries exhibited slightly different mean edit rates (9.67% vs. 9.44%), we performed an error-rate-matched sensitivity analysis (Fig. 4b and Table 2). Each extracted read was globally aligned to its nearest reference strand using deterministic minimum-edit alignment to determine its joint substitution, insertion, and deletion counts (*S, I, D*). From these stratified pools, each of the 10 paired trials drew 20,400 real observed reads without replacement (80× maximum coverage) such that both configurations satisfied the exact same joint (*S, I, D*) count distribution at every tested coverage prefix (1×–80×), yielding a common mean edit rate of 5.41% (2.10% substitutions, 1.13% insertions, and 2.18% deletions; Supplementary Section S3). Reference alignments were used solely to construct the stratified read pools and were never provided to clustering, reconstruction, or decoding.

#### LDPC coset-replay analysis

To evaluate the long-block IRA LDPC decoder under experimentally observed reconstruction errors, we perform a coset-replay analysis using reads from separately synthesized and sequenced DNA storage libraries. We evaluate reads at their original mean edit rate of approximately 1.27% and from error-matched subsets at 5.41% (Supplementary Section S4).

Read sampling, clustering, anchor-guided splitting, reconstruction and strand index assignment are performed as in the experimental RS pipeline. For each reconstructed strand *i* passing length validation, we compute the residual bit-error vector *e*_real_[*i*] = *r*_phys_[*i*] ⊕ *c*_phys_[*i*], where *r*_phys_[*i*] and *c*_phys_[*i*] denote the reconstructed and reference coded bit vectors, respectively. This error vector is transferred onto the corresponding IRA LDPC codeword segment as *r*_IRA_[*i*] = *c*_IRA_[*i*] ⊕ *e*_real_[*i*]. Missing or invalid-length strands remain erasures, with a prior bit-error probability of 0.50.

This procedure evaluates the IRA LDPC decoder using experimentally observed residual bit-error patterns and strand erasures transferred from separately encoded libraries. Sequence-dependent effects specific to physically synthesized IRA LDPC codewords are outside the scope of this evaluation.

### 4.6 Neural sequencing error simulator (Seq2seqRNN-176)

The pretrained Seq2seqRNN nanopore channel model in the DNA Storage Toolkit [16, 31] was trained on 110-nucleotide strands and loses decoder attention alignment beyond roughly 130 nucleotides. To simulate realistic 176-nucleotide nanopore reads for cross-ECC and scalability evaluations, we constructed a strictly cluster-disjoint 176-nucleotide dataset (240,000 training, 10,000 validation, and 12,000 test read–reference pairs) by edit-aligned splicing of real 110-nucleotide Microsoft nanopore clusters [22] at randomized interior cut points in [76, 100], preserving empirical nanopore substitution, insertion, and deletion patterns across the full 176-nucleotide length.

We trained a one-layer bidirectional GRU encoder with a one-layer attention GRU decoder (hidden dimension 128; 463,752 parameters) using AdamW (learning rate 10*^−^*^3^, weight decay 10*^−^*^3^, batch size 512) for 30 epochs on an NVIDIA RTX PRO 6000 GPU, selecting the best validation checkpoint at epoch 24 (validation cross-entropy 0.2263, held-out test loss 0.2270). Held-out evaluation on 12,000 test reads and 1,000 clusters verified close agreement with empirical nanopore reads in positional error profile (mean absolute positional difference 0.265 percentage points), read-length distribution (175.52 ± 3.40 vs. 175.41 ± 2.89 nucleotides), and downstream DBMA reconstruction accuracy at 5× and 10× coverage (Supplementary Section S1, Fig. S1 and Table S1).

### 4.7 Scalability to larger DNA storage pools

For the multi-block scaling evaluation (Fig. 6), we encoded the public-domain NASA Artemis II photograph *Home in the Distance* (art002e020922, 6 April 2026; 1920 × 1280 JPEG, 336,000 bytes; SHA-256: 375a415b34196d4c9f113521d1275fb6ac89fdc194990e0ad8c5811bf6fe3d4d) into *B* = 40 independent Reed–Solomon blocks of 255 strands (*N* = 10,200 distinct 176-nucleotide payload strands). Before encoding, payload bytes were whitened by reversible XOR with a deterministic SHA-256 counter-mode keystream to suppress homopolymer runs and low-entropy sequence collisions across dark regions of the image.

Each 176-nucleotide strand reserves eight nucleotides (two bytes) for a global (block_id, strand_idx) header capable of addressing up to 65,280 strands. Without anchors, the remaining 168 nucleotides (42 bytes) per strand are encoded with RS(255, 200) (55 parity strands; 42 × 200 = 8,400 bytes per block). With anchors, 160 nucleotides (40 bytes) per strand are encoded with RS(255, 210) (45 parity strands; 40 × 210 = 8,400 bytes per block, zero padding), and the eight-nucleotide anchor CTCTGGAA is inserted at offset 84. We evaluated pools of *N* ∈ {255, 2,040, 5,100, 10,200} strands (*B* ∈ {1, 8, 20, 40} blocks; 8.4–336 kB) across five paired randomized seeds using Seq2seqRNN-176 reads. Retrieval operated blindly using 32-thread C++ locality-sensitive hashing clustering (hash–anchor length difference 5 for *N* ≥ 2,040 and 4 for *N* = 255), 32-thread BBS or Ensemble reconstruction, blind 16-bit header decoding (resolving duplicate address collisions in favour of the larger cluster and marking missing or invalid slots as RS erasures), and simultaneous byte-exact SHA-256 verification across all *B* blocks.

### 4.8 End-to-end retrieval protocol and statistical analysis

Each 255-strand end-to-end comparison uses ten paired randomized trials, with the same random seed used for the configurations with and without anchors (seed*_r_* = 20262140 + 1000(*r* − 1) for *r* = 1, …, 10). Within each trial, nested read sets are evaluated in increments of *n* reads, where *n* is the number of reference strands, from 1× to 80× coverage as needed. We record the first tested coverage at which the SHA-256 hash of the recovered file matches that of the original file. The multi-block experiments follow the same procedure using five paired trials per pool size. Sequencing coverage is defined as the number of sampled, primer-demultiplexed and trimmed payload reads divided by the number of designed reference strands.

We report the sample mean and standard deviation of the minimum successful coverage for each configuration. Mean coverage savings are calculated as *c̅_wo_* − *c̅_wi_*, where *c̅_wo_* and *c̅_wi_* denote the mean coverages without and with anchors, respectively. Relative coverage reductions are calculated as 100(*c̅_wo_* − *c̅_wi_*)*/c̅_wo_*. We also report the number of paired trials in which anchoring reduces, leaves unchanged, or increases the required coverage.

For the ten-trial comparisons, two-sided 95% confidence intervals for mean coverage savings are calculated from the exact percentile bootstrap distribution of the paired differences *c_wo,r_* − *c_wi,r_*, as described in Supplementary Section S5.3.

### 4.9 Hardware and Software

The experiments were performed on a dual-socket AMD EPYC 9355 server (64 physical cores, 128 logical CPUs) with 1 TiB RAM, running Ubuntu 24.04 LTS and Linux 6.8.0-124-generic.

### 4.10 Use of artificial intelligence

LLMs GPT and Gemini were used to assist with manuscript preparation, language refinement, proofreading, and the development and refinement of research code. All AI-assisted output was reviewed and verified by the authors, who take full responsibility for the accuracy and integrity of the manuscript and its associated code.

## Data Availability

The sequencing datasets generated during the current study are available in the NCBI Sequence Read Archive (SRA) under BioProject accession PRJNA1574624 (https://www.ncbi.nlm.nih.gov/bioproject/PRJNA1574624). The sequencing data used in the main experiments and the supplementary LDPC coset experiments are available under run accessions SRR42201102 and SRR42219876, respectively. Extracted payload datasets, reference sequences, and benchmark outputs are available at https://github.com/prongs1996/dnanchors. Public trace reconstruction benchmarks used in this study are available from their original publications [22, 24, 30].

## Code Availability

The source code for encoding, anchor-guided reconstruction, long-block IRA LDPC coding, neural simulator training, and experimental evaluation is available at https://github.com/prongs1996/dnanchors.

## Acknowledgements

We thank Djordje Jevdic for his advice and helpful discussions on trace reconstruction and DNA storage coding architectures. This research was supported by the National University of Singapore’s School of Computing under grant A-8003871-00-00.

## Author Contributions

Conceptualization: P.S. and B.G.; Methodology: P.S. and G.G.Y.; Software: P.S. and G.G.Y.; Investigation: P.S., G.G.Y., D.S. and Z.L.; Formal analysis: P.S. and G.G.Y.; Supervision: W.-F.W.; Writing, review and editing: all authors.

## Supplementary information

The manuscript is accompanied by Supplementary Information providing additional methodological details, experimental results, and analyses.

