## Supplementary material for "Mid-strand anchors reduce sequencing coverage in DNA data storage without sacrificing density": Supplmentary File

#### Overview

Sections S1 and S2 describe the sequencing simulator and long-block IRA LDPC code. Section S3 documents the experimental libraries and matched-error sampling. Section S4 evaluates LDPC decoding using experimentally observed reconstruction errors. Section S5 reports the anchor-design comparison, additional reconstruction experiments and individual paired trial results.

#### Supplementary Section S1: Training and validation of Seq2seqRNN-176

The pretrained `Seq2seqRNN` nanopore sequencing model distributed with the DNA Storage Toolkit [1, 2] was trained on 110-nucleotide strands from the Microsoft dataset [3]. When applied to 176-nucleotide reference strands, the model generated truncated reads with a mean length of 131.6 nucleotides before padding and a mean edit rate of approximately 29.5%. We therefore retrained the model to reproduce nanopore sequencing errors on 176-nucleotide strands.

##### *Dataset.*

We partitioned the 10,000 nanopore clusters from Microsoft into disjoint training, validation and test sets before constructing the longer sequences. Within each set, pairs of clusters were combined by splicing reference sequences and their edit-aligned reads at interior cut points drawn uniformly from $[76, 100]$. The resulting 176-nucleotide reference sequences and corresponding noisy reads retained local error patterns from the experimental data. This yielded 240,000 training pairs, 10,000 validation pairs and 12,000 test pairs, together with 1,000 held-out clusters containing at least ten reads each for reconstruction evaluation.

##### *Model training.*

We used the toolkit's one-layer bidirectional GRU encoder and one-layer GRU decoder with additive attention (vocabulary size 8, hidden dimension 128, 463,752 parameters). Training was performed for 30 epochs on an NVIDIA RTX PRO 6000 GPU using

AdamW with a learning rate of $10^{-3}$, weight decay of $10^{-3}$, gradient norm clipping at 1.0, batch size 512 and random seed 10. We selected the checkpoint at epoch 24, which had the lowest validation cross-entropy (0.2263); the held-out test loss was 0.2270. The checkpoint SHA-256 is:
`38338ae9fcf99807da0a3d8abcd6ec92ae8af2fe57720c8b95e5abb075820629`.

##### *Validation.*

The simulated and held-out spliced experimental reads have similar mean edit rates (5.730% and 5.717%, respectively), read-length distributions and positional error profiles (Supplementary Table S1 and Fig. S1). We also compare downstream DBMA reconstruction at $5\times$ and $10\times$ coverage. The mean absolute differences in positional reconstruction error probability are 0.0109 and 0.0063, respectively. The validation characterizes local error patterns and downstream reconstruction accuracy; splicing may alter long-range error dependencies.

**Table S1 Held-out validation of `Seq2seqRNN-176` on 176-nucleotide test reads and clusters.** Metrics compare 12,000 spliced experimental nanopore test reads and 1,000 held-out test clusters against reads generated by the retrained `Seq2seqRNN-176` model. DBMA error rates are expressed as probabilities; pp denotes percentage points.

| **Validation metric** | **Spliced test reads** | `Seq2seqRNN-176` |
| --- | --- | --- |
| Total per-nucleotide edit rate (%) | 5.717 | 5.730 |
| Substitution / insertion / deletion (%) | 1.780 / 1.801 / 2.136 | 1.746 / 1.856 / 2.128 |
| Mean read length $\pm$ s.d. (nt) | $175.41 \pm 2.89$ | $175.52 \pm 3.40$ |
| Mean edit distance $\pm$ s.d. (edits) | $10.06 \pm 4.22$ | $10.08 \pm 4.84$ |
| Edit rate by strand quarter (%) | 5.50 / 5.60 / 5.63 / 6.00 | 5.48 / 5.67 / 5.53 / 6.05 |
| First / middle / last 10 nt (%) | 6.48 / 5.57 / 6.79 | 6.35 / 5.39 / 7.00 |
| Mean abs. edit-rate difference (pp) | 0.265 (across 176 positions) | |
| DBMA ($5\times$): error / exact recovery | 0.1808 / 15.1% | 0.1862 / 16.9% |
| DBMA ($5\times$): mean abs. error difference | 0.0109 | |
| DBMA ($10\times$): error / exact recovery | 0.0905 / 50.1% | 0.0873 / 53.4% |
| DBMA ($10\times$): mean abs. error difference | 0.0063 | |

**a)**

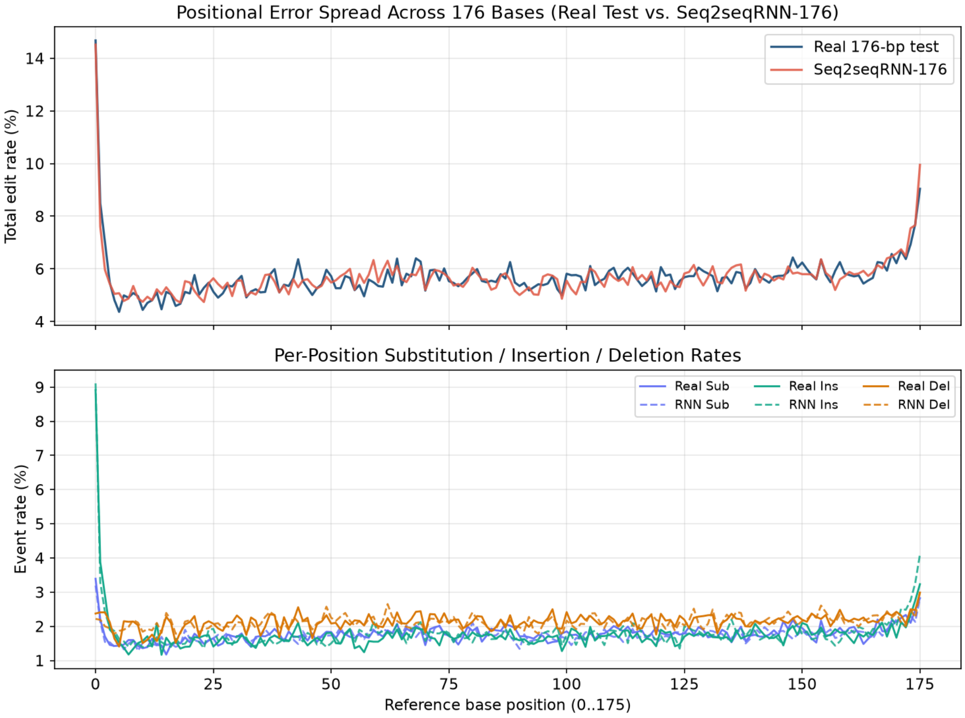


**b)**

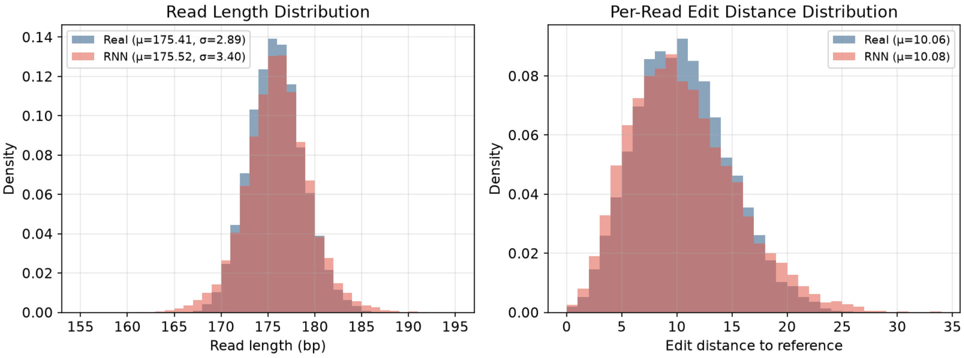


**Fig. S1 Held-out validation of `Seq2seqRNN-176`. a**, Positional total edit rate (upper) and substitution, insertion and deletion rates (lower) across 176 nucleotide positions, comparing 12,000 spliced experimental nanopore test reads with simulated reads. The mean absolute difference in positional total edit rate is 0.265 percentage points. **b**, Distributions of read length (left) and per-read edit distance (right). **c,d**, DBMA positional reconstruction error profiles on 1,000 held-out test clusters at $5\times$ and $10\times$ coverage, respectively (continued on the following page). The mean absolute differences in positional error probability are 0.0109 and 0.0063, respectively.

**Figure S1 (continued)**

**c)**

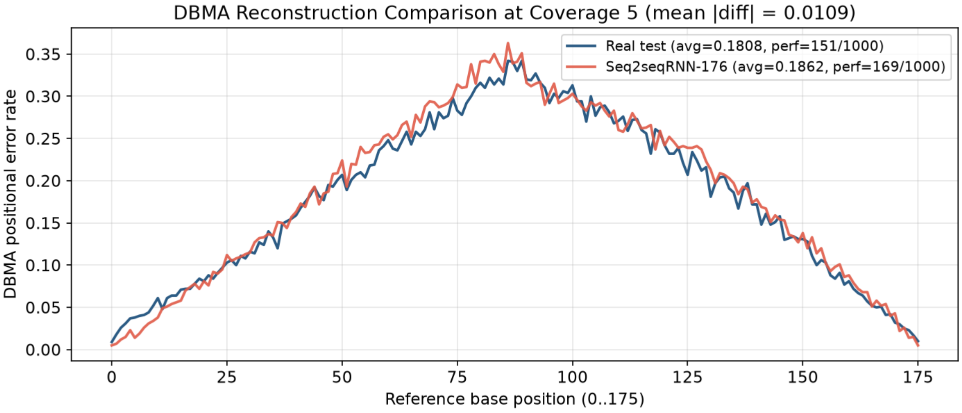



**d)**

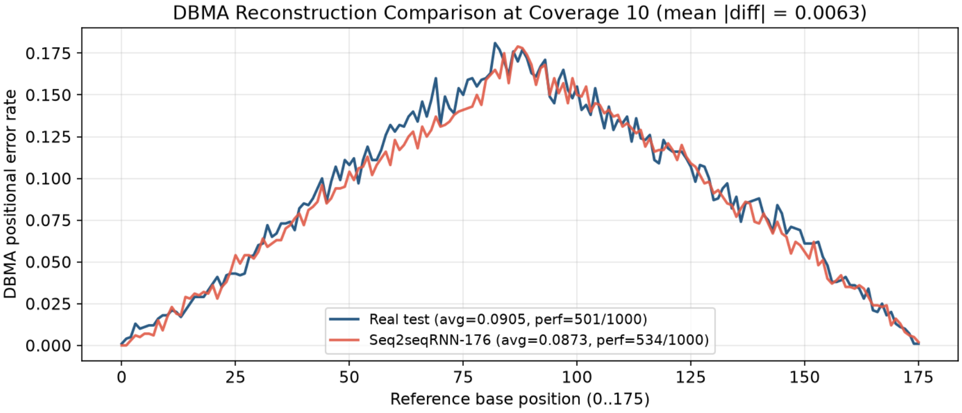

### Supplementary Section S2: Long-block IRA LDPC outer code

##### *Motivation for long-block LDPC coding.*

Binary LDPC codes can be applied independently across corresponding bit positions in a DNA storage encoding unit, analogous to the row-wise Reed–Solomon architecture illustrated in Fig. 1b of the main manuscript. For an encoding unit of 255 strands, this produces independent codewords of length 255 bits.

The physical libraries used to obtain experimental reconstruction errors for the coset-replay analysis (Supplementary Section S4) were encoded using this short-block architecture. The parity-check matrices used for these libraries contained duplicate columns at 28 and 72 positions in the configurations without and with anchors, respectively, permitting weight-two codewords.

We additionally evaluated full-rank short-block parity-check matrices with distinct weight-three columns using belief propagation with ordered-statistics decoding. Under reconstruction errors generated using Seq2seqRNN-176, between 18 and 59 of the 328–344 independent codewords failed to decode in preliminary experiments. These observations motivated the use of a single long-block LDPC code spanning the entire encoding unit.

##### *Code construction.*

We construct systematic irregular repeat–accumulate (IRA) LDPC codes [4, 5] with the same synthesis budget and code rates as the RS configurations. Both encode $K = 70{,}520$ information bits (8,815 bytes) across 255 strands:

- **Without anchors:** $N = 87{,}720$ coded bits and $M = 17{,}200$ parity bits, giving rate $R = 205/255$. Each strand contains 344 coded bits and an eight-bit index (176 nucleotides in total, excluding primers).
- **With anchors:** $N = 83{,}640$ coded bits and $M = 13{,}120$ parity bits, giving rate $R = 215/255$. Each strand contains 328 coded bits, an eight-bit index and the eight-nucleotide anchor `CTCTGGAA`, again giving 176 nucleotides excluding primers.

The parity-check matrix has the form $H = [H_1 \mid H_2] \in \mathbb{F}_2^{M \times N}$, where $H_1 \in \mathbb{F}_2^{M \times K}$ is a deterministic balanced sparse matrix with distinct columns of weight four. The accumulator submatrix $H_2 \in \mathbb{F}_2^{M \times M}$ is lower bidiagonal, with $H_2[i, i] = 1$ for $0 \leq i < M$ and $H_2[i, i - 1] = 1$ for $1 \leq i < M$; all other entries are zero. Since $H_2$ is invertible over $\mathbb{F}_2$, $H$ has full row rank. The columns of $H$ are nonzero and distinct, precluding weight-one and weight-two codewords. For an information vector $u$, the parity vector $p$ is obtained by solving $H_2 p = H_1 u \pmod 2$ through forward substitution. With the fixed column weight of $H_1$, systematic encoding takes $O(N)$ time.

##### *Decoding.*

Codeword bits are interleaved in round-robin order across the 255 strands to distribute the effects of strand loss and localized reconstruction errors. We decode using serial product–sum belief propagation (`ldpc` v2.4.1, at most 100 iterations). Bits from valid reconstructed strands are assigned a prior error probability of 0.02; bits from missing or invalid-length strands receive an erasure prior of 0.50.

### Supplementary Section S3: Sequencing libraries and matched-error sampling

##### *Experimental sequencing libraries.*

The two 255-strand Reed–Solomon libraries used for direct end-to-end validation were synthesized, amplified and sequenced as described in the Methods of the main manuscript.

The two additional 255-strand DNA storage libraries used for the LDPC coset-replay analysis were sequenced in a separate run on a MinION Mk1B instrument equipped with an R10.4.1 flow cell (FLO-MIN114, Oxford Nanopore Technologies), using the Ligation Sequencing Kit V14 (SQK-LSK114). Sequencing was performed using MinKNOW v25.05.14, with a configured run duration of 48 h and an actual duration of approximately 46.2 h. Basecalling was performed using Dorado v7.9.8 with the super-accurate basecalling model (400 bps). A minimum quality score of Q10 was applied, yielding 42,799,589 quality-passing reads. Primer demultiplexing, orientation normalization and flanking-primer trimming yielded 5,802,297 extracted payload reads without anchors and 5,885,241 payload reads with anchors.

##### *Read-level error analysis.*

Reads from both sequencing runs were demultiplexed using the flanking 20-nucleotide PCR primers, oriented consistently and trimmed to remove primers. Each extracted read was aligned to its nearest 176-nucleotide reference strand using deterministic minimum-edit global alignment. The alignment provides substitution, insertion and deletion counts relative to the reference.

Supplementary Table S2 reports the read counts and error rates for the two RS libraries used in the direct end-to-end experiments and the two additional libraries used in the LDPC coset-replay analysis, hereafter termed the coset-replay libraries. Together, the four libraries yielded 16,146,188 extracted payload reads. Primer sequences and the anchor motif are listed in Supplementary Table S3.

**Table S2 Read counts and error rates of the four Oxford Nanopore libraries.** Error rates (%) are computed from deterministic minimum-edit global alignments of extracted payload reads, excluding flanking primers, to their nearest 176-nucleotide reference strands. Med. denotes median read edit distance (in edits); zero-error denotes the number of reads with edit distance zero.

| Library | Reads | Sub% | Ins% | Del% | Total% | Med. | Zero-error |
| --- | ---: | ---: | ---: | ---: | ---: | ---: | ---: |
| RS, without anchors | 1,382,747 | 3.68 | 1.85 | 4.14 | 9.67 | 16.0 | 198 |
| RS, with anchors | 3,075,903 | 3.59 | 1.81 | 4.04 | 9.44 | 16.0 | 491 |
| Coset replay, without anchors | 5,802,297 | 0.47 | 0.30 | 0.49 | 1.25 | 1.0 | 2,684,089 |
| Coset replay, with anchors | 5,885,241 | 0.48 | 0.31 | 0.50 | 1.28 | 1.0 | 2,685,236 |

**Table S3** **PCR primer sequences and mid-strand anchor specification for the experimentally sequenced libraries.**

| Library | Forward (20 nt) | Reverse (20 nt) |
| --- | --- | --- |
| RS, without anchors | ATGCGCTGTATGTAACGACC | GCGACATGATGGCCACTTAT |
| RS, with anchors | ATTACGACCGAACCTATGCG | ACCGGCTAATTGACCTAACG |
| Coset replay, without anchors | GTTGCGAACAAGCCGATGAT | GTAATACGCGACTTAAGCCG |
| Coset replay, with anchors | AGCTAACCTGCACCGATTGT | GGTATCTACCGCCTGAACAT |
| Anchor motif | CTCTGGAA at offset 84 (zero-based positions 84–91) | |

The two sequencing runs used different basecalling models and minimum quality thresholds, with fast basecalling and Q8 filtering for the RS libraries and super-accurate basecalling and Q10 filtering for the coset-replay libraries. These differences may contribute to the substantially lower read error rates observed in the coset-replay libraries. Within each sequencing run, the configurations with and without anchors were sequenced and basecalled under the same conditions.

##### *Matched-error sampling.*

The two RS libraries have mean read edit rates of 9.67% and 9.44% without and with anchors, respectively; the corresponding rates for the coset-replay libraries are 1.25% and 1.28%. To evaluate the effect of anchoring under matched read-level error distributions, we constructed matched subsets at a target total edit rate of approximately 5.41%, corresponding to the equal-weight mean of the four library-level error rates. The matched subsets have substitution, insertion and deletion rates of 2.100%, 1.128% and 2.184%, respectively (rounded values).

We stratified the reads by their joint substitution, insertion and deletion counts $(S, I, D)$ and specified integer sampling quotas for these strata. In each of ten paired trials, 20,400 reads were drawn without replacement from each library. The quotas and sampling order ensured that the joint distribution of $(S, I, D)$ counts was identical between the configurations at each evaluated coverage, from $1\times$ to $80\times$ in increments of 255 reads. Coverage is calculated as the number of sampled payload reads divided by the 255 designed reference strands, consistent with the definition in the main manuscript. Reference alignments were used to construct the matched subsets but were not supplied to clustering, anchor localization, reconstruction or strand index assignment.

This post hoc matched-error analysis complements the unstratified experiments by evaluating anchoring under identical joint distributions of substitution, insertion and deletion counts. The procedure selects lower-error reads from the RS libraries and higher-error reads from the coset-replay libraries. Error positions, sequence-context effects, strand abundance and amplification bias may differ between libraries.

### Supplementary Section S4: LDPC coset replay using experimental reads

##### ***Procedure.***

To evaluate the long-block IRA LDPC decoder under experimentally observed reconstruction errors, we perform coset replay using the two additional sequencing libraries described in Supplementary Section S3. These libraries were encoded using the short-block LDPC architecture described in Supplementary Section S2.

We subsample reads from the coset-replay libraries at their original mean edit rate of approximately 1.27% and at the matched error rate of 5.41%. Reads are clustered using the C++ Levenshtein clusterer, split at the anchor where applicable, reconstructed using BBS or Ensemble, and assigned to strand indices 0–254 as in the RS experiments. The reference sequences are not used during clustering, anchor localization, reconstruction or strand index assignment.

Let $c_{\mathrm{phys}}[i]$ denote the coded bit vector of physical reference strand $i$, $r_{\mathrm{phys}}[i]$ the reconstructed coded bit vector assigned to index $i$, and $c_{\mathrm{IRA}}[i]$ the corresponding interleaved IRA LDPC bits assigned to strand $i$. These vectors exclude the strand index and, where applicable, the anchor. After reconstruction and index assignment, we compute the residual bit-error vector

$$e_{\mathrm{real}}[i] = r_{\mathrm{phys}}[i] \oplus c_{\mathrm{phys}}[i].$$

For each valid-length reconstruction, we transfer the residual error vector onto the corresponding IRA LDPC bits by applying the coset shift $m[i] = c_{\mathrm{phys}}[i] \oplus c_{\mathrm{IRA}}[i]$:

$$r_{\mathrm{IRA}}[i] = r_{\mathrm{phys}}[i] \oplus m[i] = c_{\mathrm{IRA}}[i] \oplus e_{\mathrm{real}}[i]. \tag{S1}$$

Missing and invalid-length strands remain erasures, with a prior bit-error probability of 0.50. The resulting bit vectors are deinterleaved and decoded using the long-block IRA LDPC decoder described in Supplementary Section S2.

Coset replay evaluates the IRA LDPC decoder using residual bit-error patterns and strand erasures obtained from experimental reads. The transformation preserves these observed error patterns, with sequence-dependent effects specific to physically synthesized IRA LDPC codewords outside the scope of the evaluation.

##### ***Results.***

At the matched error rate of 5.41%, anchoring reduces mean minimum coverage by 14.4% with BBS and 10.6% with Ensemble (Supplementary Table S4 and Fig. S2a). The 95% bootstrap confidence intervals for mean paired savings are [0.6, 2.2] for BBS and [0.0, 2.1] for Ensemble. The LDPC coset-replay configurations require lower mean coverage than the matched RS configurations.

At the original lower error rate of approximately 1.27%, mean minimum coverage ranges from $4.7\times$ to $5.0\times$ across the two reconstruction methods and anchor configurations, with both confidence intervals for paired savings including zero (Supplementary Fig. S2b). Typically, 10–25 of the 255 strands are missing in this coverage range. These

**Table S4 LDPC coset-replay coverage results.** Coverage values are means ± sample standard deviations across ten paired trials; both configurations achieved byte-exact file recovery in all coset-replay trials. Savings are coverage without anchors minus coverage with anchors, with exact percentile bootstrap 95% confidence intervals (CI; see Supplementary Section S5.3). Reduction is the percentage decrease in mean coverage relative to the configuration without anchors; negative values indicate increased coverage. W/T/L denotes the number of paired trials in which anchoring reduces, leaves unchanged, or increases the required coverage, respectively.

| | **Coverage (×)** | | | | |
|---|---|---|---|---|---|
| **Method** | **Without** | **With** | **Saved [95% CI]** | **Reduction** | **W/T/L** |
| *Error-matched reads (5.41%)* | | | | | |
| BBS | $9.70 \pm 0.82$ | $8.30 \pm 0.82$ | $1.40\ [0.6, 2.2]$ | 14.4% | 8/1/1 |
| Ensemble | $11.30 \pm 0.82$ | $10.10 \pm 1.29$ | $1.20\ [0.0, 2.1]$ | 10.6% | 7/2/1 |
| *Original reads (approximately 1.27%)* | | | | | |
| BBS | $4.70 \pm 0.48$ | $4.90 \pm 0.57$ | $-0.20\ [-0.6, 0.2]$ | −4.3% | 1/6/3 |
| Ensemble | $5.00 \pm 0.67$ | $4.80 \pm 0.63$ | $0.20\ [-0.3, 0.6]$ | 4.0% | 4/4/2 |

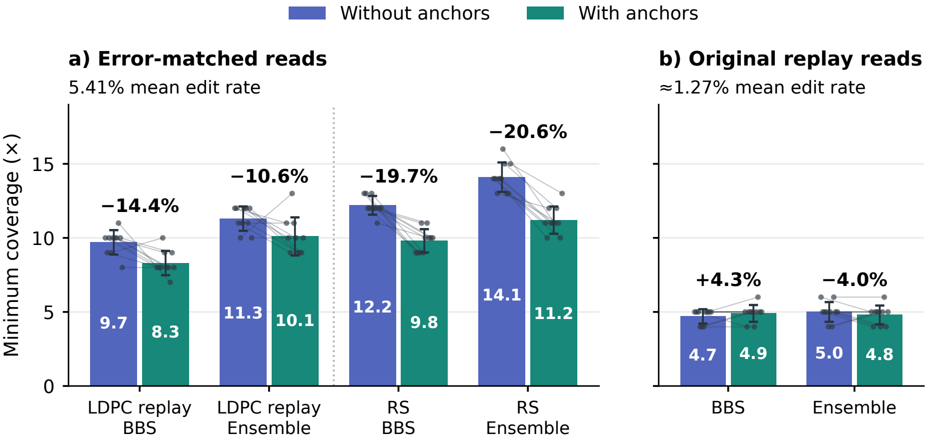


**Fig. S2 Coverage for LDPC coset replay at two sequencing error rates.** **a**, Error-matched reads (5.41% mean edit rate), with direct experimental RS results shown for reference. **b**, Reads from the coset-replay libraries at their original mean edit rate of approximately 1.27%. LDPC replay denotes the long-block IRA LDPC decoder evaluated using experimentally observed residual reconstruction errors and strand erasures. Bars and error bars indicate the mean and sample standard deviation of minimum successful coverage across ten paired trials. Individual observations are shown as points, with lines connecting corresponding trials for the two configurations. Percentages above the bars indicate the relative change in mean coverage achieved by introducing anchors, with negative values indicating a reduction in coverage. The RS results provide an experimental reference for the LDPC coset-replay evaluation, with the two evaluations using separately sequenced DNA libraries rather than isolating the effect of the outer code.

observations illustrate the changing balance between synchronization and outer error-correction requirements as strand erasures become relatively more important at lower read error rates.

### Supplementary Section S5: Additional evaluations and individual trial results

#### S5.1 One eight-nucleotide anchor versus two four-nucleotide anchors

We compare two ways of allocating eight nucleotides to anchors in a 176-nucleotide strand: one central anchor (`CTCTGGAA` at offset 84) or two shorter anchors (`ACGT` at offset 56 and `CATG` at offset 116). The first configuration yields two 84-nucleotide reconstruction segments; the second yields three 56-nucleotide segments. Both use motifs without proper prefix–suffix overlaps. For the eight-nucleotide anchor, we use search-window half-width $\Delta w = 24$ and maximum edit distance $e_{\text{max}} = 3$; for the four-nucleotide anchors, we use $\Delta w = 20$ and $e_{\text{max}} = 1$. We evaluate 255 strands at $10\times$ coverage using `Seq2seqRNN-176` reads.

Edit accuracy is defined as $1 - d_{\text{Lev}}(\hat{s}, s)/|s|$, where $\hat{s}$ is the reconstructed sequence, $s$ is the reference sequence and $d_{\text{Lev}}$ denotes Levenshtein distance. Exact strand recovery is defined as the fraction of reconstructed strands that match their reference sequences exactly.

The fraction of reads with a unique best match is 91.06% for the eight-nucleotide anchor, compared with 75.22% and 81.49% for the two shorter anchors (Supplementary Table S5). The single eight-nucleotide anchor achieves comparable reconstruction accuracy across DBMA, POA and Ensemble while providing higher unique-best-match rates, supporting its selection for the end-to-end evaluations.

**Table S5 Comparison of a single eight-nucleotide central anchor ($1 \times 8$ nt) against two four-nucleotide anchors ($2 \times 4$ nt) at equal anchor budget.** Evaluated on 255 strands of 176 nucleotides at $10\times$ coverage using `Seq2seqRNN-176` reads. Paired values in the reconstruction rows denote edit accuracy and exact strand recovery, respectively. The two unique-best-match rates for the four-nucleotide anchors are reported separately.

| **Metric** | **None** | $1 \times 8$ **nt** | $2 \times 4$ **nt** |
| --- | --- | --- | --- |
| Unique-best-match rate (%) | — | **91.06** | 75.22 / 81.49 |
| DBMA: edit / exact (%) | 99.20 / 54.51 | 99.27 / 53.33 | 99.27 / 52.94 |
| POA: edit / exact (%) | 99.77 / 81.96 | 99.76 / 81.18 | 99.76 / 81.96 |
| Ensemble: edit / exact (%) | 99.79 / 82.35 | 99.81 / **84.71** | 99.81 / **84.71** |

#### S5.2 Additional end-to-end evaluations using POA and DBMA

In addition to BBS and Ensemble in the main manuscript, we evaluate standalone POA and DBMA using the equal-budget `Seq2seqRNN-176` protocol with ten paired trials. For POA, anchors reduce mean minimum coverage by 36.6% with both RS and IRA LDPC, with lower coverage in every paired trial (Supplementary Table S6).

With standalone DBMA and RS, anchoring reduces residual reconstruction base errors by 57.1% at $80\times$ coverage, although neither configuration achieves file recovery within the tested coverage range. With IRA LDPC, evaluated at $10\times$ increments from

$10\times$ to $80\times$, anchoring reduces the residual bit-error rate by approximately 49% and enables exact file recovery in three of ten trials (at $40\times, 40\times$ and $70\times$). The unanchored configuration achieves no successful recoveries.

**Table S6 Simulated end-to-end recovery using standalone POA.** Coverage values are means $\pm$ sample standard deviations across ten paired trials, all achieving exact file recovery in both configurations. The savings and exact percentile bootstrap confidence intervals follow Supplementary Section S5.3.

| | Coverage ($\times$) | | | | |
| --- | --- | --- | --- | --- | --- |
| **ECC** | **Without** | **With** | **Saved [95% CI]** | **Reduction** | **W/T/L** |
| RS | $14.50 \pm 1.65$ | $9.20 \pm 0.79$ | $5.30$ $[4.4, 6.2]$ | 36.6% | 10/0/0 |
| LDPC | $19.40 \pm 6.35$ | $12.30 \pm 1.64$ | $7.10$ $[3.6, 11.3]$ | 36.6% | 10/0/0 |

#### S5.3 Individual paired coverage results

Supplementary Table S7 reports the first tested coverage achieving exact file recovery for each paired trial in the eight main-text comparisons, two additional POA comparisons and four LDPC coset-replay comparisons. The shared trial seeds are $\text{seed}_r = 20262140 + 1000(r - 1)$ for $r = 1, \ldots, 10$.

For the ten-trial comparisons, confidence intervals for mean paired savings are computed from the exact nonparametric bootstrap distribution. Let $d_r$ be the difference between the minimum successful coverages without and with anchors in trial $r$. The ten-fold convolution of the empirical discrete distribution of $d_r$ gives the distribution of the sum of ten independent bootstrap draws. Dividing by ten gives the bootstrap distribution of the mean paired savings. The endpoints of the two-sided 95% percentile bootstrap confidence interval are obtained from the 2.5th and 97.5th percentiles of this distribution using the inverse cumulative distribution function.

#### S5.4 Multi-block scaling results

Supplementary Table S8 reports individual and aggregate results for the simulated pools in Fig. 6 of the main manuscript. The largest pool comprises 40 blocks of 255 strands encoding the 336,000-byte NASA Artemis II photograph *Home in the Distance* (`art002e020922`). Across the four pool sizes and two reconstruction methods, anchors reduce required coverage in 39 of 40 paired comparisons, with one tie and no losses. Mean successful read-splitting rates range from 99.97% to 99.99% over the evaluated pools.

**Table S7 Individual paired minimum coverages (reads divided by 255).** Each entry lists *without anchors / with anchors* minimum coverage for the shared random seed. RS denotes Reed–Solomon; LDPC* denotes IRA LDPC coset replay; Ens. denotes Ensemble.

| Experiment | R01 | R02 | R03 | R04 | R05 | R06 | R07 | R08 | R09 | R10 |
|---|---|---|---|---|---|---|---|---|---|---|
| *Experimental nanopore reads (Reed–Solomon)* | | | | | | | | | | |
| Orig. RS (9.55%), BBS | 17/13 | 18/14 | 17/12 | 16/13 | 15/13 | 17/13 | 18/13 | 18/14 | 19/14 | 18/13 |
| Orig. RS (9.55%), Ens. | 26/16 | 34/17 | 30/19 | 29/16 | 24/17 | 27/17 | 28/16 | 27/18 | 25/18 | 31/16 |
| Match. RS (5.41%), BBS | 13/9 | 13/9 | 12/9 | 12/11 | 13/9 | 12/10 | 12/11 | 11/10 | 12/10 | 12/10 |
| Match. RS (5.41%), Ens. | 14/11 | 14/10 | 13/12 | 14/11 | 14/11 | 16/11 | 15/12 | 13/11 | 13/10 | 15/13 |
| *Simulated nanopore reads (`Seq2seqRNN-176`, 5.73%)* | | | | | | | | | | |
| Sim. RS, BBS | 11/8 | 11/8 | 9/8 | 9/8 | 11/9 | 11/7 | 11/7 | 9/8 | 12/7 | 10/7 |
| Sim. RS, Ens. | 11/8 | 14/10 | 14/9 | 12/9 | 14/8 | 12/9 | 16/8 | 13/9 | 14/10 | 13/10 |
| Sim. LDPC, BBS | 12/8 | 12/9 | 11/8 | 11/9 | 11/9 | 12/10 | 10/11 | 11/9 | 12/9 | 12/8 |
| Sim. LDPC, Ens. | 21/10 | 15/13 | 14/11 | 14/10 | 20/15 | 14/12 | 16/13 | 14/13 | 19/11 | 15/12 |
| *Additional simulated POA results (`Seq2seqRNN-176`, 5.73%)* | | | | | | | | | | |
| Sim. RS, POA | 13/8 | 17/10 | 17/9 | 13/9 | 14/8 | 14/9 | 16/10 | 13/9 | 15/10 | 13/10 |
| Sim. LDPC, POA | 29/10 | 16/13 | 14/11 | 15/10 | 21/15 | 23/14 | 16/13 | 14/13 | 31/12 | 15/12 |
| *LDPC coset replay* | | | | | | | | | | |
| Match. LDPC* (5.41%), BBS | 10/8 | 9/8 | 10/8 | 9/10 | 10/9 | 10/8 | 10/8 | 11/7 | 10/9 | 8/8 |
| Match. LDPC* (5.41%), Ens. | 12/11 | 12/10 | 11/9 | 10/13 | 11/11 | 12/10 | 12/9 | 11/9 | 12/9 | 10/10 |
| Orig. LDPC* (1.27%), BBS | 5/5 | 5/4 | 5/5 | 4/5 | 4/5 | 4/4 | 5/5 | 5/6 | 5/5 | 5/5 |
| Orig. LDPC* (1.27%), Ens. | 6/5 | 5/4 | 5/5 | 5/5 | 4/5 | 5/4 | 4/5 | 6/6 | 5/4 | 5/5 |

**Table S8 Individual and aggregate multi-block scaling results ($N = 255$ to 10,200 strands, `Seq2seqRNN-176`).** Entries under R01–R05 report *without anchors / with anchors* minimum coverage for simultaneous byte-exact recovery across all $B$ blocks (RS$(255, 200)$ without anchors vs. RS$(255, 210)$ with an eight-nucleotide anchor; 8,400 bytes per block). Mean clustering and reconstruction wall-clock times ($t_{\mathrm{cl}}/t_{\mathrm{rec}}$, in seconds) are reported for the anchored configuration using 32 threads. File sizes in the first column are in kB (1 kB = 1,000 bytes). Change is the percentage change in mean coverage relative to the configuration without anchors. Split is the proportion of reads successfully split. Ens denotes Ensemble.

| $N$ (size) | Alg. | R01 | R02 | R03 | R04 | R05 | Mean ($\times$) | Change | Split | $t_{\mathrm{cl}}/t_{\mathrm{rec}}$ |
|---|---|---|---|---|---|---|---|---|---|---|
| 255 (8.4k) | BBS | 9/8 | 9/8 | 9/9 | 12/8 | 9/7 | $9.6 \to 8.0$ | **−16.7%** | 99.99% | 0.07/0.08 |
| 255 (8.4k) | Ens | 13/9 | 12/9 | 13/9 | 16/9 | 16/8 | $14.0 \to 8.8$ | **−37.1%** | 99.97% | 0.07/0.09 |
| 2,040 (67.2k) | BBS | 9/8 | 10/8 | 11/8 | 12/10 | 11/8 | $10.6 \to 8.4$ | **−20.8%** | 99.98% | 0.25/0.44 |
| 2,040 (67.2k) | Ens | 15/11 | 15/10 | 13/10 | 12/9 | 15/11 | $14.0 \to 10.2$ | **−27.1%** | 99.98% | 0.28/0.22 |
| 5,100 (168k) | BBS | 10/8 | 10/8 | 11/8 | 10/8 | 10/8 | $10.2 \to 8.0$ | **−21.6%** | 99.98% | 0.67/0.96 |
| 5,100 (168k) | Ens | 16/10 | 14/9 | 15/10 | 17/10 | 15/10 | $15.4 \to 9.8$ | **−36.4%** | 99.98% | 0.71/0.45 |
| 10,200 (336k) | BBS | 10/8 | 10/9 | 11/9 | 9/8 | 10/8 | $10.0 \to 8.4$ | **−16.0%** | 99.98% | 1.36/5.45 |
| 10,200 (336k) | Ens | 17/11 | 16/12 | 16/11 | 15/10 | 17/10 | $16.2 \to 10.8$ | **−33.3%** | 99.98% | 1.49/0.92 |

### Data Availability

The sequencing dataset used for the supplementary LDPC coset experiments is available in the NCBI Sequence Read Archive (SRA) under BioProject accession

PRJNA1574624 and run accession SRR42219876 (https://www.ncbi.nlm.nih.gov/sra/SRR42219876). Extracted payload datasets, reference sequences, and supporting benchmark outputs are available at https://github.com/prongs1996/dnanchors.
